# Multitask sequence-to-omics models learn spurious off-target effects of predictive motifs across cell contexts

**DOI:** 10.64898/2026.12.07.772074

**Authors:** Kamal Obbad, Surag Nair, Alan Min, Kyle Daniels, William S. Noble, Jacob Schreiber, Anshul Kundaje

## Abstract

Supervised deep learning sequence-to-omics models are used to decipher regulatory sequence logic, predict variant effects, and design synthetic sequences. These applications implicitly assume that a model’s predicted response to changing a sequence feature reflects that feature’s causal biological effect in the target cell context. Testing contemporary single-task and multitask chromatin accessibility models with complementary sequence attribution and counterfactual perturbation methods, we find that all evaluated multitask models assign biologically implausible effects to well-understood sequence motifs in off-target cell contexts. Selecting training loci that exhibit differential signal across cell contexts and are enriched for distinct sequence motifs is sufficient to induce these spurious associations; multitask training amplifies them, and they persist after fine-tuning on single-task data due to overlapping, entangled representations. Standard model evaluations miss these artifacts, which substantially distort counterfactual predictions of motif effects and can be exploited during model-guided sequence design. By contrast, single-task models trained with compositionally matched backgrounds are unaffected, and we demonstrate that these models can guide counterfactual fine-tuning of multitask models to suppress spurious motif responses without degrading predictive performance.

## Introduction

Transcription factors (TFs) bind sequence motifs in cis-regulatory DNA elements to regulate chromatin accessibility and transcription across cell contexts. Deciphering these cell-context-specific sequence codes is essential for understanding gene regulation and interpreting functional noncoding genetic variation. Supervised deep learning sequence-to-omics (S2O) models address this problem by learning predictive mappings from genomic DNA to genome-wide omics profiles^1–16^.

Contemporary S2O models differ along four design axes. First, prediction targets range from binary peak versus background labels in Basset, DeepSEA, Beluga and Sei^8,11,12,17^ to binned quantitative signals in Basenji, Enformer, Borzoi and Cerberus^13–15,18^ and base-resolution profiles in BPNet, ChromBPNet and AlphaGenome^9,10,16^. Second, across experiments, single-task models such as BPNet and ChromBPNet fit individual assays independently, sequence-only multitask models such as DeepSEA, Borzoi and AlphaGenome pair shared sequence representations with separate outputs for predefined tracks, and cell-state-conditioned models such as ChromDragoNN^19^, Corgi^20^, scooby^21^, Bolero^22^ and AlphaGenome-2^23^ condition on auxiliary cell-state inputs to enable generalization to new cellular contexts. Third, receptive fields span ∼1–2 kb in DeepSEA and ChromBPNet to hundreds of kilobases or 1 Mb in Borzoi and both AlphaGenome versions to capture distal regulation. Fourth, training-locus selection defines which genomic regions a model uses for training: ChromBPNet uses high-signal regions (peaks) and low-signal background regions matched to the G/C content of peaks, DeepSEA trains on a cross-cell-type union of peaks^11^, and Borzoi and AlphaGenome use tiles spanning the entire genome distributed across cross-validation folds^14,16^. Guided primarily by cross-validated accuracy at held-out loci, the dominant sequence-only paradigm, exemplified by Borzoi and AlphaGenome, has converged on long-context multitask models trained across thousands of regulatory and transcriptional experiments and cell contexts using genome-wide tiles.

Beyond predicting held-out tracks, S2O models support three counterfactual applications. First, to uncover cis-regulatory logic, attribution methods such as in silico saturation mutagenesis (ISM)^11,24^, DeepLIFT/DeepSHAP^25,26^ and gradient-based saliency^27,28^ estimate per-base contributions, motif-discovery tools such as TF-MoDISco and TF-MINDI consolidate high-scoring subsequences into motifs^29,30^, and in silico perturbations probe motif insertion, deletion, copy-number, spacing and interaction syntax^9,10,31^. Second, S2O models are used for zero-shot prediction of genetic variant effects by contrasting reference and alternate alleles^10–12,14,16^. Third, S2O models can be employed to guide synthetic sequence design via iterative editing, activation maximization, or generative approaches^32–38^. Critically, each of these three applications involves querying the model counterfactually, assuming that its predicted response to a sequence perturbation reflects the causal biological effect in the target cell context. This is the key assumption that we interrogate in this work.

Growing empirical evidence shows that design choices that improve cross-validated accuracy at held-out loci do not guarantee reliable counterfactual predictions. For example, gains in held-out track accuracy often fail to yield equivalent improvements on distal enhancer perturbations^16,39,40^, regulatory variant effects^10,41–44^ or inter-individual expression differences^45–51^, largely because models trained on cross-locus variation struggle to learn calibrated long-range interactions and subtle within-locus variant effects. Beyond these challenges, observational training on endogenous omics profiles introduces a distinct causal pitfall even for strong local cis-regulatory features: the training loss rewards any sequence pattern that helps explain cross-locus signal variation, whether causal in the queried cell type or merely correlated with locus identity. Because cell types from distinct developmental lineages exhibit signal across largely non-overlapping sets of regulatory elements, a motif that causally increases signal (e.g., chromatin accessibility) in one lineage is depleted from elements specific to contrasting lineages, allowing an S2O model to use that motif as evidence for lower signal in cell types where its cognate TF is inactive or unexpressed. Multitask training can compound this vulnerability: while shared representations improve statistical efficiency across related tasks^52,53^, they can also propagate spurious associations^54^, making motifs learned for one cellular program available to every other task readout. Because these non-causal sequence–signal correlations recur on held-out chromosomes, standard cross-validation cannot detect when models rely on them.

Reliance on such non-causal proxies exemplifies shortcut learning, in which models exploit feature–label correlations that fail under distribution shift or intervention^55–58^. Although shortcut learning is well documented in domains such as medical imaging, where classifiers can rely on scanner cues rather than pathology^56^, how regulatory motifs themselves could act as cross-context shortcuts in S2O models and the impact of different S2O design choices on this question have not been systematically investigated. Existing counterfactual benchmarks focus on natural variants or single-base substitutions at endogenous loci^10,11,14,16,18^, which rarely test whether models assign biologically plausible effects to intact TF motifs across on- and off-target cell types. Yet accurate motif-level responses are essential for regulatory syntax discovery and sequence design, where spurious off-target motif effects can be mistaken for genuine regulatory logic in attribution maps or exploited to inflate differential cell-type specificity. Addressing this gap requires testing controlled motif perturbations across cell contexts and dissecting how locus selection, shared representations, and task readouts shape those responses.

Here, we systematically audit cross-context motif responses across single-task and multitask S2O models spanning binary, binned and base-resolution outputs, focusing on chromatin accessibility and motifs of well-characterized lineage TFs with clear expectations of directional context-specific roles. Across every multitask model we examined (DeepSEA/Beluga, Enformer, Borzoi and AlphaGenome), motifs that promote accessibility in specific lineages, including OCT–SOX, AP-1 and HNF4A, receive biologically implausible repressive predictions in off-target cell types where their cognate TFs are inactive or unexpressed. In contrast, matched single-task ChromBPNet models trained on peaks and GC-matched backgrounds are unaffected. Combining controlled construction of genomic training sets, synthetic multitask simulations with exact ground truth and hidden-layer probing, we show that selecting training loci that exhibit differential signal across cell contexts and are enriched for distinct sequence motifs is sufficient to induce spurious negative motif effects, multitask training amplifies these effects, and standard fine-tuning on individual tasks with peaks and GC-matched backgrounds fails to remove them because motifs from different cell types remain entangled in the shared representation. Moreover, greedy regulatory sequence design exploits these spurious off-target repressive effects to inflate predicted cell-type specificity. Finally, using ChromBPNet as a counterfactual referee to fine-tune only the linear output head of AlphaGenome suppresses spurious motif repression while preserving base-resolution genomic prediction accuracy. Together, these findings establish counterfactual motif auditing as an essential complement to held-out locus and variant benchmarks and show how task-specific reference models can guide more causally faithful multitask S2O models.

## Results

### Multitask models learn implausible repressive effects of lineage-specific pioneer factor motifs on chromatin accessibility in off-target cell contexts

Our investigation was motivated by our previous study using S2O models to understand the cis-regulatory code of chromatin accessibility dynamics during somatic reprogramming from human dermal fibroblasts to induced pluripotent stem cells (iPSCs)^59^. These two cell states exhibit highly contrastive chromatin accessibility landscapes governed by distinct TF repertoires. Pluripotent stem cell chromatin is extensively shaped by the composite OCT–SOX motif, bound cooperatively by the pioneer factors OCT4 and SOX2 to establish and maintain accessible regulatory elements^60–63^. OCT4 and SOX2 are almost exclusively expressed in pluripotent cells and are transcriptionally silent in fibroblasts. Conversely, fibroblast-accessible regulatory elements are dominated by AP-1 motifs, bound by somatic bZIP factors that are broadly expressed across fibroblasts and diverse differentiated cell types. Because ESC-specific and fibroblast-specific accessible elements are largely mutually exclusive across the genome, the positive association of OCT–SOX with ESC accessibility could induce a negative marginal association (depletion) between OCT–SOX and fibroblast accessibility. A multitask S2O model trained jointly across these contexts could exploit this statistical depletion to lower predicted fibroblast accessibility at OCT–SOX-containing sequences. Yet such a repressive effect is causally implausible in fibroblasts, where OCT4 and SOX2 are absent. Comparing predicted OCT–SOX effects in pluripotent cells versus dermal fibroblasts therefore provides a clean directional test for cross-context spurious motif effects.

Consistent with this hypothesis, AlphaGenome, Borzoi and Enformer—spanning both binned and base-resolution long-context multitask architectures—each assigned negative nucleotide attributions to endogenous OCT–SOX motifs when predicting dermal-fibroblast DNase-seq accessibility (ENCODE ENCSR000EPO; **Fig. 1a**), treating the intact motif as evidence for reduced accessibility. To test whether this behavior held systematically across genomic loci, we scanned the genome with FIMO for OCT–SOX motif matches and ablated 400 endogenous OCT–SOX matches located within 200–500 bp from dermal-fibroblast DNase peak summits by dinucleotide-shuffling each motif while holding flanking sequence fixed (**Fig. 1b**). Defining the motif effect as the log₂ fold change between intact and ablated predictions, such that negative values indicate motif-driven repression, AlphaGenome predicted significantly lower fibroblast accessibility when OCT–SOX was intact (median log₂FC −0.009, mean −0.051; one-sided Wilcoxon signed-rank test, P = 3.9 × 10⁻⁷; **Fig. 1c**).

**Figure 1.**
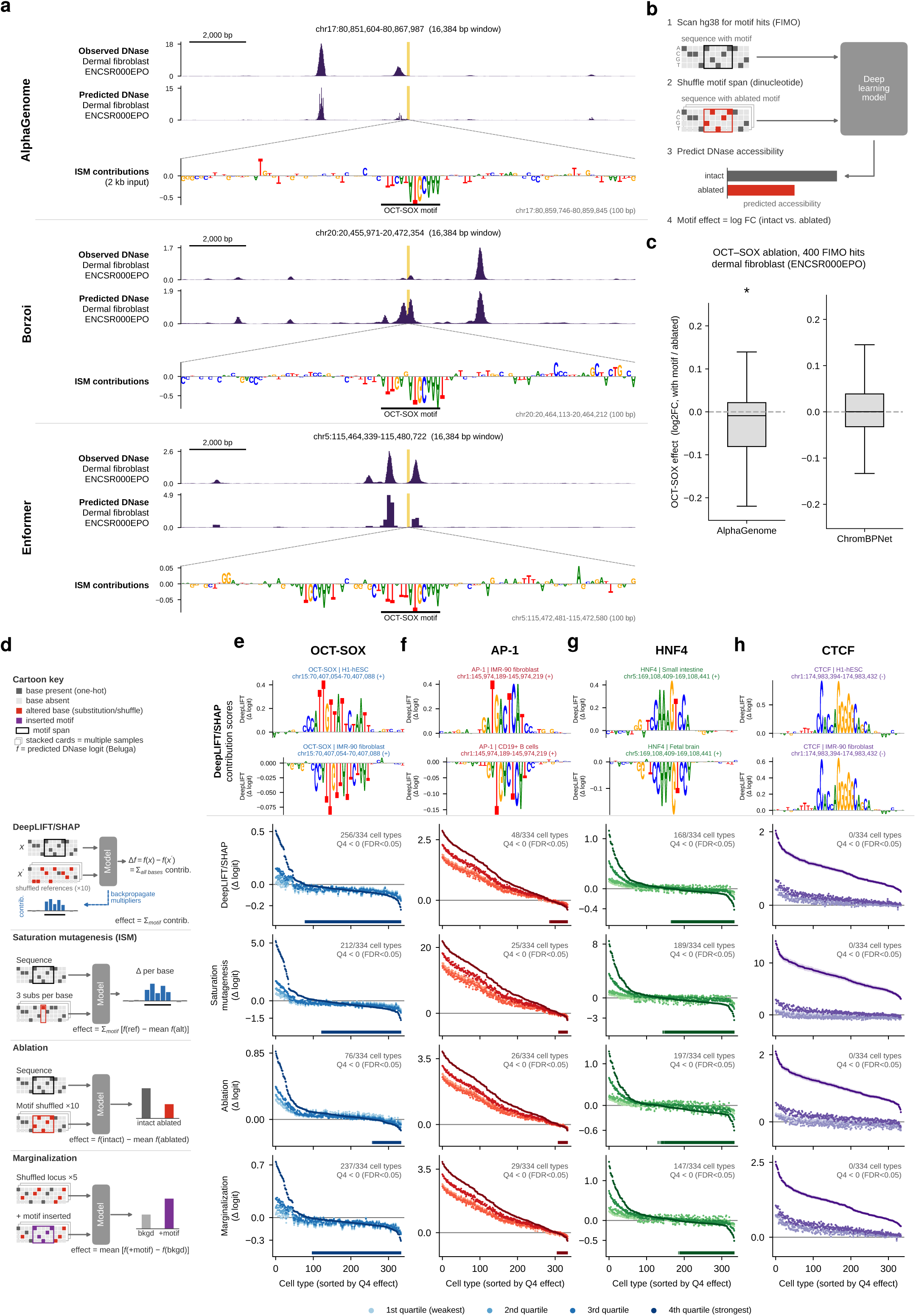
Multitask sequence-to-omics models assign implausible repressive effects to lineage motifs in off-target cell contexts. **(a)** Observed and predicted dermal-fibroblast DNase-seq profiles (ENCODE ENCSR000EPO; observed signal ENCFF302JEV) from AlphaGenome (top, track CL:0002551; chr17:80,859,790–80,859,802), Borzoi (middle, target ENCFF302JEV; chr20:20,464,157–20,464,169) and Enformer (bottom, target ENCFF302JEV; chr5:115,472,525–115,472,537) across 16,384-bp windows centered on endogenous OCT–SOX FIMO matches. Below each track, in silico saturation mutagenesis (ISM) nucleotide contribution scores are shown across the central 100-bp region (zoom lines; black bars mark OCT–SOX motifs). Each single-base substitution was scored by the log₂ fold change in predicted DNase signal summed over the central 2,048 bp, with letter height equal to minus the mean over the three alternative bases (negative letters indicate bases that lower predicted accessibility). AlphaGenome profile tracks used the full 524,288-bp input and AlphaGenome ISM used a 2,048-bp input. Scale bars, 2,000 bp. **(b)** Schematic of endogenous motif ablation. Genome-wide FIMO matches in GRCh38 are ablated by shuffling the motif span while holding flanking sequence fixed, and the motif effect is defined as the log₂ fold change in predicted accessibility between the intact and ablated sequences. **(c)** Endogenous motif ablation effects across 400 OCT–SOX FIMO matches located 200–500 bp from dermal-fibroblast DNase peak summits (ENCFF184KAM), with the central 14 bp dinucleotide-shuffled at the same 400 sites for both models. AlphaGenome (track CL:0002551, 2,048-bp input, signal summed over ±500 bp): median log₂FC −0.009, mean −0.051, one-sided Wilcoxon signed-rank test P = 3.9 × 10⁻⁷. ChromBPNet (trained on ENCSR000EPO, 2,114-bp input, 1,000-bp count head): median log₂FC +0.0001, P = 0.65. Boxes show the median and interquartile range (IQR); whiskers extend to 1.5 × IQR. **(d)** Schematics of four motif-effect estimators evaluated on pre-sigmoid DNase logits (f) in DeepSEA/Beluga, aligned with the rows of **e–h**. DeepLIFT/SHAP: base attributions computed against 10 dinucleotide-shuffled references and summed across the motif span. Saturation mutagenesis (ISM): reference logit minus the mean logit of the three alternative single-base substitutions at each motif position, summed across the motif span. Ablation: intact sequence logit minus the mean logit across 10 random base permutations of the motif span. Marginalization: mean logit difference when inserting the motif into the center of 5 dinucleotide shuffles of its native 2,000-bp locus. **(e–h)** Motif-effect estimates in DeepSEA/Beluga across 334 DNase tasks for genome-wide JASPAR FIMO matches of OCT–SOX (MA0142.1, Pou5f1::Sox2; **e**), AP-1 (MA0476.1, FOS; **f**), HNF4A (MA0114.4; **g**) and CTCF (MA0139.1; **h**). Top, example DeepLIFT/SHAP contribution logos (20 dinucleotide-shuffled references; motif ±10 bp in motif orientation) at a single Q4 match in an on-target versus off-target cell type: OCT–SOX in H1-hESC and IMR-90 fibroblast (**e**), AP-1 in IMR-90 fibroblast and CD19⁺ B cells (**f**), HNF4A in small intestine and fetal brain (**g**), and CTCF in H1-hESC and IMR-90 fibroblast (positive in both; **h**). Bottom, mean motif effect (Δ pre-sigmoid logit) across 3,000 sampled hits per genome-wide FIMO score quartile (Q1 weakest to Q4 strongest; darker shades indicate stronger quartiles) in each of the 334 cell types, sorted by Q4 mean effect; shading indicates the 95% confidence interval of the Q4 mean. Colored bars along the x-axis mark cell types with Q4 effects significantly below zero (one-sided Wilcoxon signed-rank test, Benjamini–Hochberg FDR < 0.05; task counts indicated in each panel).

To test whether these negative off-target responses depended on the attribution estimation method or generalized to short-context binary multitask classifiers and other lineage-specific TFs, we evaluated 334 DNase tasks in DeepSEA/Beluga using four complementary methods: DeepLIFT/SHAP attribution, ISM, endogenous motif ablation and motif-insertion marginalization in dinucleotide-shuffled versions of each motif’s native 2-kb locus (**Fig. 1d, Methods**). Although OCT–SOX^60^, AP-1, and HNF4A promote chromatin accessibility in their cognate cellular contexts^64,65^, across DNase tasks they exhibited positive effects in on-target lineages but significant negative effects across many off-target cell types (**Fig. 1e-g**). Stratifying genome-wide FIMO motif matches into match-score (surrogate for affinity) quartiles showed that these negative responses were strongest in the top motif-score quartile (Q4), reaching significance in 76–256 of 334 DNase tasks for OCT–SOX, 25–48 for AP-1 and 147–197 for HNF4A across the four estimators (Benjamini–Hochberg FDR < 0.05; **Fig. 1e–g**) and ruling out weak or degenerate sequence matches. Relative to each motif’s strongest on-target Q4 effect (in iPSCs for OCT–SOX, IMR-90 fibroblasts for AP-1 and small intestine for HNF4A), significant negative off-target effects had median magnitudes across the four estimators of 5–12% (reaching 16–47% in the most negative task) for OCT–SOX, 3–5% (reaching 8–14%) for AP-1 and 5–11% (reaching 35–46%) for HNF4A (**Methods**). By contrast, the ubiquitous architectural factor CTCF produced exclusively positive or neutral Q4 effects across all four estimators (0 of 334 tasks with Q4 < 0 at FDR < 0.05; **Fig. 1h**), providing a consistent positive control.

Extending genome-wide motif ablations across all DNase tracks in Enformer, Borzoi and AlphaGenome confirmed analogous affinity-dependent negative effects for OCT–SOX, HNF4A and AP-1 in off-target cell types, while CTCF remained consistently non-negative (**Supplementary Fig. 1a**). Thus, spurious off-target repression of accessibility is a pervasive property of sequence-only multitask S2O models spanning binary, binned and base-resolution outputs and kilobase to sub-megabase receptive fields, and is consistently detected by both local attributions and counterfactual perturbations.

### Single-task models avoid spurious off-target repressive motif effects across accessibility and TF binding

Next, we compared the multitask models against a pretrained single-task ChromBPNet model trained on the exact same dermal-fibroblast DNase-seq experiment (ENCODE ENCSR000EPO). ChromBPNet fits a single assay using accessible peaks paired with GC-matched non-peak background regions while accounting for enzyme cleavage bias^10^, providing a matched single-task reference for the identical dataset. Across the same 400 endogenous OCT–SOX sites evaluated in **Fig. 1c**, ChromBPNet predicted no significant repressive ablation effect (median log₂FC +0.0001; one-sided Wilcoxon P = 0.65; **Fig. 1c**).

As a complementary gain-of-motif test, we inserted four copies of OCT–SOX into the flanks (±150 and ±200 bp from the peak center, outside the accessible core so that endogenous summit-proximal binding sites remained intact) of the 120 highest-signal dermal-fibroblast DNase peaks and compared predicted accessibility over the central ∼1-kb window between the motif-inserted and unedited wild-type sequences (**Fig. 2a**). AlphaGenome predicted pronounced repression relative to wild type across these enhancers (median log₂FC −0.56; two-sided Wilcoxon P = 6 × 10⁻²¹), whereas ChromBPNet predicted minimal change on the identical sequence pairs (median log₂FC −0.08; P = 0.07; paired model difference P = 1 × 10⁻¹³; **Fig. 2b**). Enformer and Borzoi similarly predicted strong fibroblast repression relative to wild type on the same 120 enhancers (medians −0.76 and −0.53; both P < 10⁻¹⁹; **Supplementary Fig. 2a**). Base-resolution profiles at a representative chr8 enhancer illustrate how successive OCT–SOX insertions progressively collapse AlphaGenome’s predicted fibroblast DNase peak while leaving ChromBPNet’s predicted profile intact (**Fig. 2c,d**).

**Figure 2.**
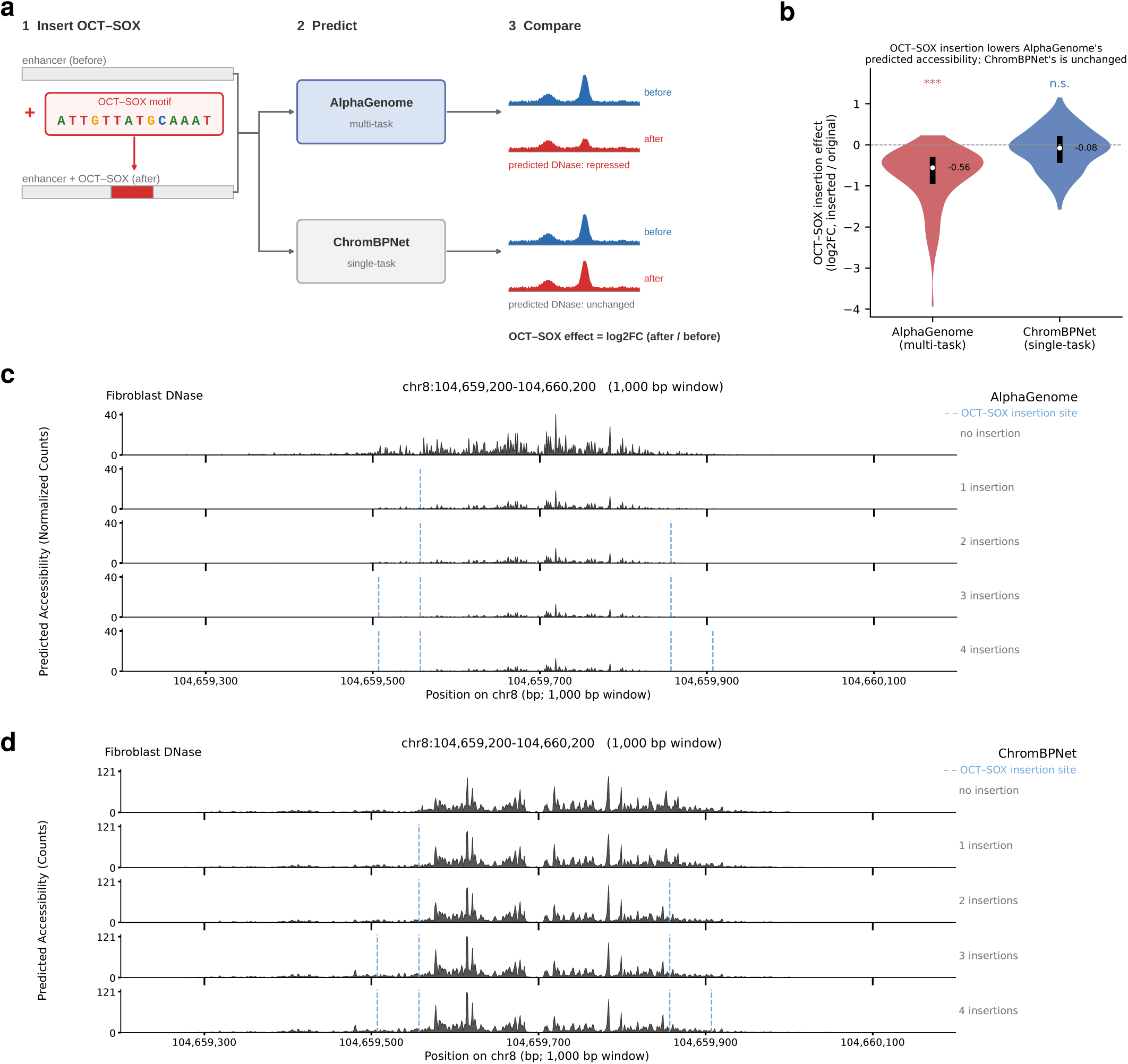
Single-task ChromBPNet does not predict spurious OCT–SOX repression in dermal fibroblasts. **(a)** Schematic of the counterfactual motif-insertion test. OCT–SOX motifs are inserted into the flanks of active dermal-fibroblast enhancers, predicted DNase accessibility is computed before and after insertion by both AlphaGenome and a matched single-task ChromBPNet model, and the motif effect is quantified as log₂FC(inserted / original). **(b)** Predicted OCT–SOX insertion effects across the 120 highest-signal dermal-fibroblast DNase peaks (ENCODE ENCSR000EPO, peaks ENCFF184KAM). Four copies of the OCT–SOX consensus motif were inserted at ±150 and ±200 bp from the enhancer midpoint (outside the central core), and both models were evaluated on the identical sequence pairs: AlphaGenome (track CL:0002551, full 524,288-bp input, signal summed over the central 1,024 bp; median log₂FC −0.56, two-sided Wilcoxon signed-rank test, ***P = 6 × 10⁻²¹) and ChromBPNet (trained on ENCSR000EPO, 2,114-bp input, 1,000-bp count output; median log₂FC −0.08, P = 0.07, n.s.; paired Wilcoxon difference between models P = 1 × 10⁻¹³). White dots mark medians and black bars mark IQRs. **(c,d)** Base-resolution predicted dermal-fibroblast DNase profiles across a 1,000-bp window at a representative enhancer (chr8:104,659,200–104,660,200) for AlphaGenome (**c**) and ChromBPNet (**d**). The top track shows the unmodified enhancer, and successive tracks below add one to four OCT–SOX insertions at −150, +150, −200 and +200 bp (vertical dashed lines).

To verify that these repressive responses reflect specific recognition of OCT–SOX rather than generic sequence disruption from editing enhancer flanks, we inserted zero to eight copies of either intact OCT–SOX or a base-shuffled control motif at matched flank positions (±150 to ±300 bp) in fibroblast enhancers and compared the per-insertion log₂ signal slope of intact versus scrambled motifs across all DNase and ATAC tracks of AlphaGenome, Enformer and Borzoi (**Supplementary Fig. 2b–d**). Relative to scrambled-motif insertions, intact OCT–SOX drove expected activation in pluripotent stem cell tracks alongside significant sequence-specific repression across hundreds of somatic tracks, including fibroblasts (133, 623 and 579 significantly repressed tracks in AlphaGenome, Enformer and Borzoi, respectively, at Benjamini–Hochberg FDR < 0.05; **Supplementary Fig. 2b–d**).

To test whether spurious off-target repression extends beyond chromatin accessibility to direct TF occupancy, we inserted NRF1, YY1, MYC/MAX E-box or CTCF motifs at ±120 bp around a central REST motif in random DNA backgrounds and scored both AlphaGenome’s K562 REST ChIP-seq tracks and matched single-task BPNet models^9^ trained on the identical ENCODE experiments. Whereas the on-target REST motif strongly elevated predicted binding, flanking insertions of each unrelated motif reduced AlphaGenome’s predicted REST ChIP-seq signal by 9–17% relative to shuffled-motif controls (Wilcoxon P ≤ 5 × 10⁻³), compared with ≤3% change in the matched single-task K562 REST BPNet models for NRF1, YY1 and E-box (and a positive +0.43 log₂FC shift for CTCF in one replicate; **Supplementary Fig. 2e–g**). Spurious off-target motif repression in multitask S2O models therefore affects both accessibility and TF-binding modalities, whereas matched single-task models avoid it in both settings.

Because ChromBPNet and BPNet differ from these multitask models in both task sharing and training-locus selection, we next turned to controlled experiments to separate two mechanistic questions: whether a linear readout fitted to a frozen multitask representation responds selectively to its target motif, and how negative-locus selection and joint multitask supervision interact to induce off-target motif effects.

### A linear task head trained on a frozen multitask representation inherits off-target motif sensitivity

In endogenous chromatin assays, we judged counterfactual motif effects against well-established biological expectations of lineage-specific motif effects rather than exact ground truth. To test readout selectivity against an exact target without genomic locus-selection bias, we trained a linear head (2,004 trainable parameters) on the frozen penultimate layer of DeepSEA/Beluga to count zero to five AP-1 consensus motifs embedded in random 2-kb DNA sequences (**Fig. 3a**). We then took 100 random 2-kb backgrounds carrying two fixed AP-1 copies (at 500 and 1,500 bp), inserted a single non-overlapping test motif at the center (1,000 bp), and compared the predicted AP-1 count before and after test-motif insertion (**Fig. 3b**). Because the true AP-1 count remained two in every sequence, a selective readout should assign zero effect to all unrelated motifs.

**Figure 3.**
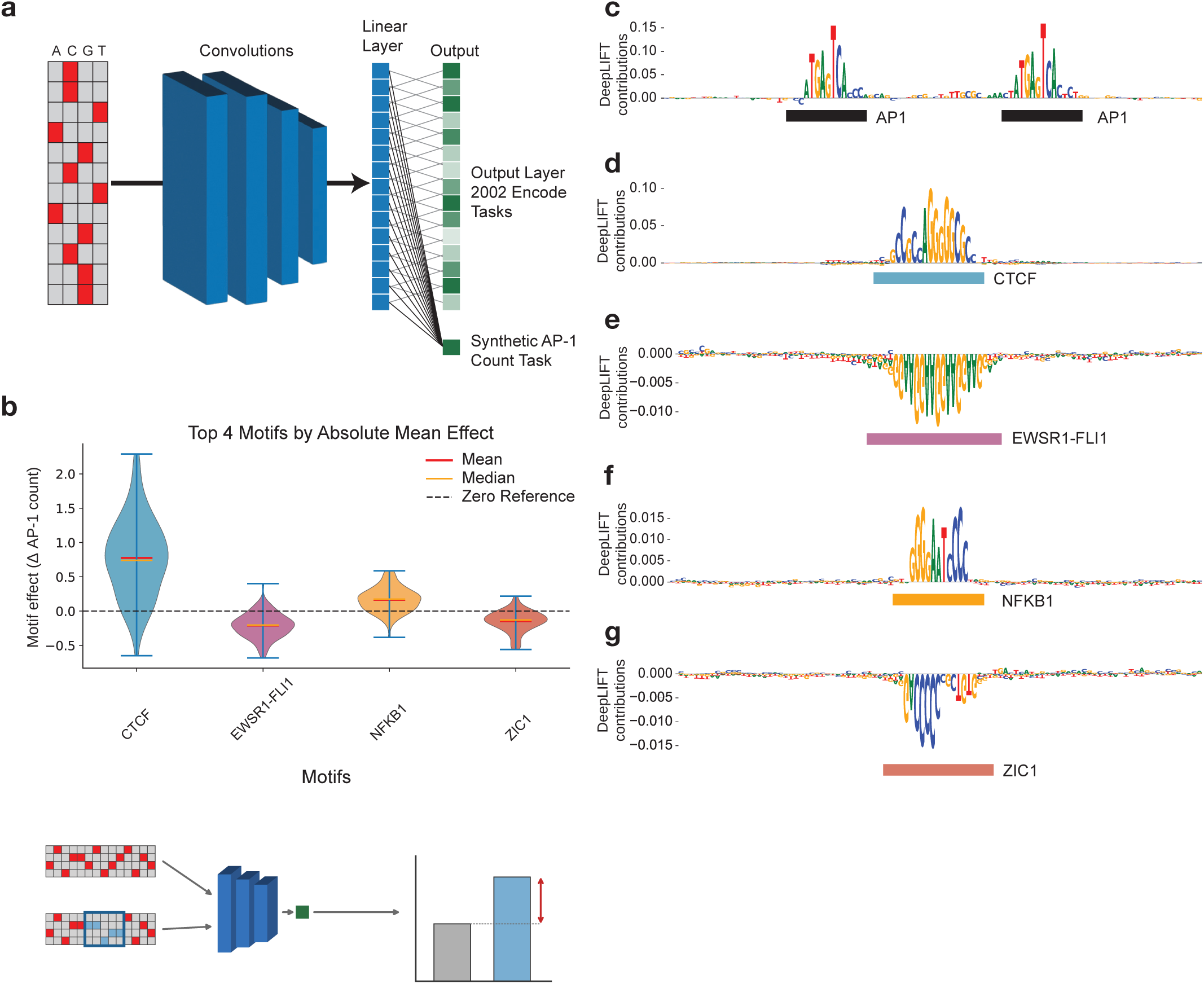
A linear AP-1 counting head trained on frozen DeepSEA/Beluga features responds to unrelated TF motifs. **(a)** Schematic of the readout-selectivity experiment. A single linear output unit (2,003 weights and 1 bias) was appended to the frozen penultimate layer of DeepSEA/Beluga and trained on synthetic 2,000-bp random DNA sequences to predict the copy number (0–5) of embedded AP-1 consensus motifs. **(b)** Top, distribution of predicted AP-1 count changes (Δ predicted count, inserted minus original) across 100 random 2,000-bp backgrounds carrying two fixed AP-1 copies (at 500 and 1,500 bp) upon inserting a single non-overlapping test motif at position 1,000 bp, shown for the four motifs with the largest absolute mean effects among 37 sequence-dissimilar Vierstra archetypes (CTCF, EWSR1–FLI1, NFKB1 and ZIC1). Horizontal lines indicate means (blue) and medians (orange); dashed line marks zero change. Bottom, schematic of the paired evaluation protocol. **(c–g)** DeepLIFT/SHAP nucleotide contribution profiles with respect to the AP-1 counting output for a baseline sequence containing only the two AP-1 copies (**c**) and averaged across the 100 backgrounds after inserting CTCF (**d**), EWSR1–FLI1 (**e**), NFKB1 (**f**) or ZIC1 (**g**) at the center (colored bars mark motif spans).

The fitted head accurately predicted AP-1 copy number on held-out random sequences (Pearson r = 0.776; **Supplementary Fig. 3a**). However, for 23 of 37 tested TF motifs dissimilar to AP-1, inserting a single copy significantly altered the predicted AP-1 count (two-sided Wilcoxon test, Benjamini–Hochberg FDR < 0.05; **Supplementary Fig. 3b,c**). Among the four motifs with the largest effects, CTCF and NFKB1 increased the predicted count, whereas EWSR1–FLI1 and ZIC1 decreased it (**Fig. 3b**). Consistent with these shifts, DeepLIFT/SHAP attributions for the AP-1 head assigned positive nucleotide contributions to inserted CTCF and NFKB1 motifs and negative contributions to EWSR1–FLI1 and ZIC1 alongside the two true AP-1 sites (**Fig. 3c–g**).

Thus, even when training labels depend solely on a single motif in random DNA, fitting a linear readout on frozen multitask features fails to isolate that motif because training sequences lacking other motifs leave off-target feature directions unconstrained. We next asked how training-locus selection and joint multitask supervision establish systematic negative cross-context associations when models are trained from scratch.

### Contrastive locus sampling induces spurious motif effects that multitask training amplifies

As noted in the Introduction, multitask S2O models typically train on either cross-cell-type peak unions or genome-wide tiles, whereas single-task models such as ChromBPNet pair assay peaks with compositionally matched background regions to avoid compositional biases. Whenever active elements from one lineage enter the training set as negative examples for another, lineage-defining motifs acquire a discriminative negative correlation even without shared multitask losses. Returning to our fibroblast-versus-ESC reprogramming contrast, we isolated the respective effects of negative-locus selection and joint multitask supervision in CNNs sharing an identical architecture and 300-bp input window.

Using FOS (AP-1) ChIP-seq peaks from IMR-90 fibroblasts and OCT4 ChIP-seq peaks from H1 human embryonic stem cells, we compared three training setups (**Fig. 4a**). First, a standard single-task FOS model was trained on FOS peaks versus GC-matched genomic background regions. Second, a union-peak single-task FOS model was trained on the union of FOS and OCT4 peaks, so OCT4-only peaks served as negative examples. Third, a two-task model was trained on the same peak union to predict FOS and OCT4 jointly. In the standard single-task FOS model, nucleotide attributions were flat across OCT–SOX sites and TF-MoDISco recovered only the activating AP-1 motif. By contrast, in both union-trained models, the FOS output assigned strong negative attributions to OCT–SOX, and TF-MoDISco recovered OCT–SOX as a repressive motif alongside the activating AP-1 motif (**Fig. 4a,b** and **Supplementary Fig. 4a–c**). Including active peaks from another lineage in the negative set is therefore sufficient on its own to induce spurious repressive motif effects, even in a single-task model.

**Figure 4.**
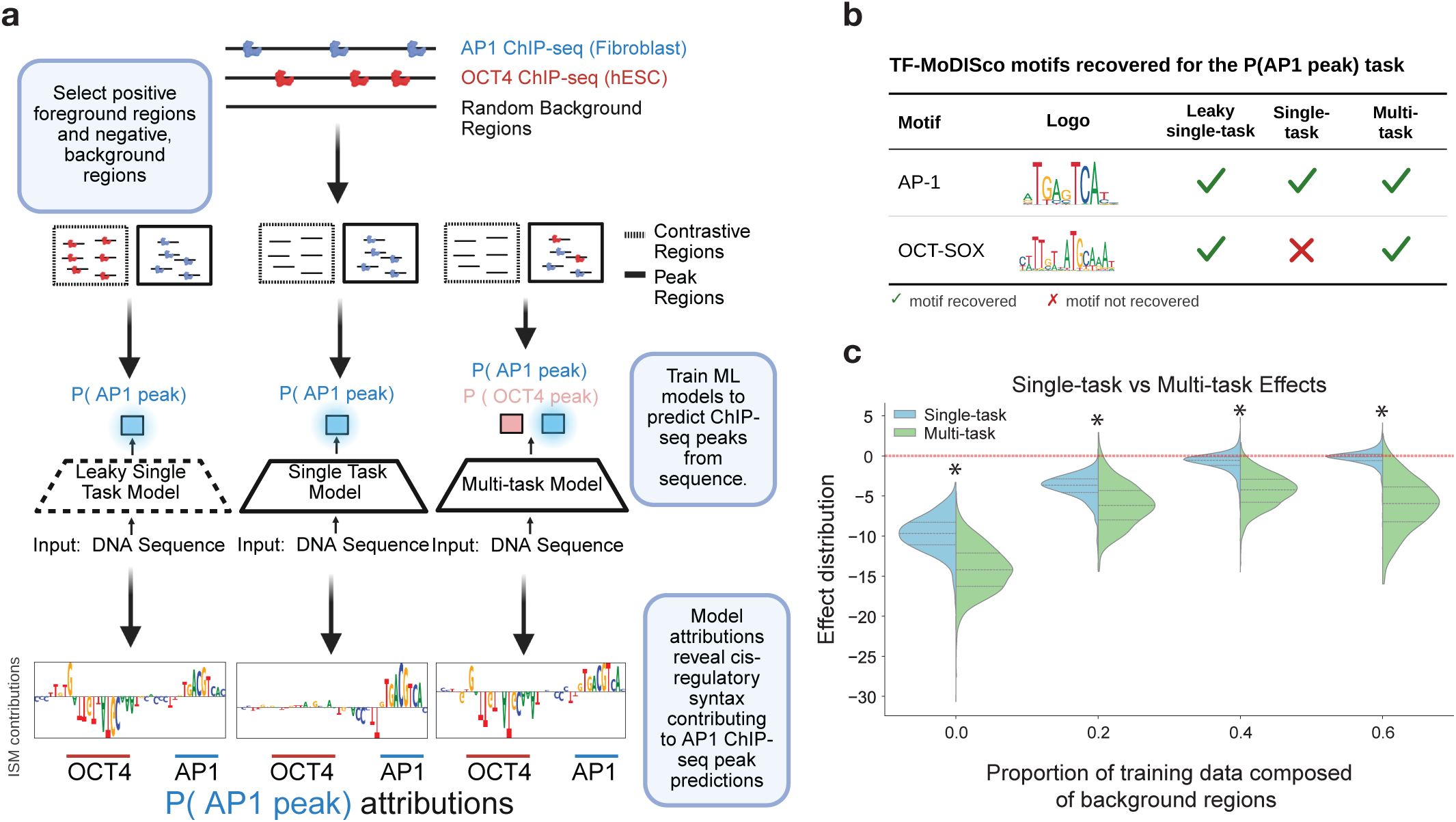
Contrastive locus selection induces spurious off-target motif effects that multitask training amplifies. **(a)** Top, schematic of three controlled CNN training setups (300-bp inputs) predicting IMR-90 fibroblast FOS (AP-1; ENCSR124AIG) ChIP-seq peaks: a union-peak (“leaky”) single-task FOS model trained on the union of fibroblast FOS peaks and H1-hESC OCT4 peaks (ENCSR000BMU) where OCT4-only peaks serve as negatives (left); a standard single-task FOS model trained on FOS peaks versus GC-matched genomic background regions (middle); and a two-task model trained on the peak union to predict both FOS and OCT4 jointly (right). Bottom, ISM nucleotide contribution scores for the P(AP-1 peak) output across an example sequence containing both an OCT–SOX and an AP-1 motif. **(b)** Summary of TF-MoDISco motifs discovered from P(AP-1 peak) contribution scores for each model. All three models recover the activating AP-1 motif, whereas both union-trained models additionally recover OCT–SOX as a repressive motif. **(c)** Split-violin distributions of predicted FOS logit changes upon inserting an OCT–SOX motif at the center of 1,000 300-bp background sequences for the union-trained single-task model (blue) and the two-task model (green) as GC-matched random background regions are added at 0%, 20%, 40% and 60% of the peak count; the x-axis reports this background-to-peak ratio, not the fraction of the training set. Dashed red line marks zero effect; asterisks indicate significant differences between single-task and multitask distributions (two-sided Mann–Whitney U test, Benjamini–Hochberg FDR < 0.05).

If this spurious repression stems from contrasting FOS peaks primarily against OCT4 peaks, then diluting the training set with GC-matched genomic background regions should weaken the shortcut. Adding GC-matched backgrounds progressively attenuated the negative effect of inserting OCT–SOX on predicted FOS binding in both union-trained models, yet the jointly trained two-task model retained a significantly stronger negative OCT–SOX response than the union-trained single-task model at every background proportion (Mann–Whitney U test, Benjamini–Hochberg FDR < 0.05; **Fig. 4c**). Across all single-task and multitask regimens and background levels, held-out FOS classification AUROC remained uniformly high (0.969–0.981; **Supplementary Fig. 4d,e**), confirming that conventional held-out locus benchmarks fail to detect severe distortions in counterfactual motif effects.

Next, we tested whether standard end-to-end fine-tuning on clean, GC-matched negatives removes this shortcut after multitask pretraining (**Supplementary Fig. 4f**). Adding a new FOS output head to the pretrained two-task model and fine-tuning all weights on FOS peaks versus GC-matched backgrounds reduced, but did not eliminate, the spurious OCT–SOX effect: the median FOS logit shift upon OCT–SOX insertion moved from −5.98 to −2.11, whereas a single-task FOS model trained from scratch showed a median shift of 0.00 (**Supplementary Fig. 4g,h**). At the same time, the fine-tuned model retained strong on-target sensitivity to AP-1 (median logit shift +15.86; **Supplementary Fig. 4g,h**). Standard task fine-tuning therefore fails to erase off-target motif associations inherited from multitask pretraining.

### Multitask models learn spurious motif effects without locus bias and encode overlapping entangled motif representations

To test whether multitask training alone can induce off-target motif effects without genomic locus-selection bias, we constructed a 50-task synthetic benchmark with known ground truth (**Fig. 5a**). Each of 100 random 10-bp motifs was assigned a positive effect size (0.2–2.0) on a random subset of the 50 tasks and zero effect on all remaining tasks. We then generated 5,000 random 2-kb DNA sequences—a deliberately data-limited regime comparable to genomic training sets—each containing one to five randomly sampled motifs, and we set each task’s label to the sum of effect sizes of its active motifs in the sequence. After training a three-layer multitask CNN to predict all 50 tasks jointly, we inserted each motif individually into random 2-kb backgrounds to measure its predicted effect on both active and inactive tasks.

**Figure 5.**
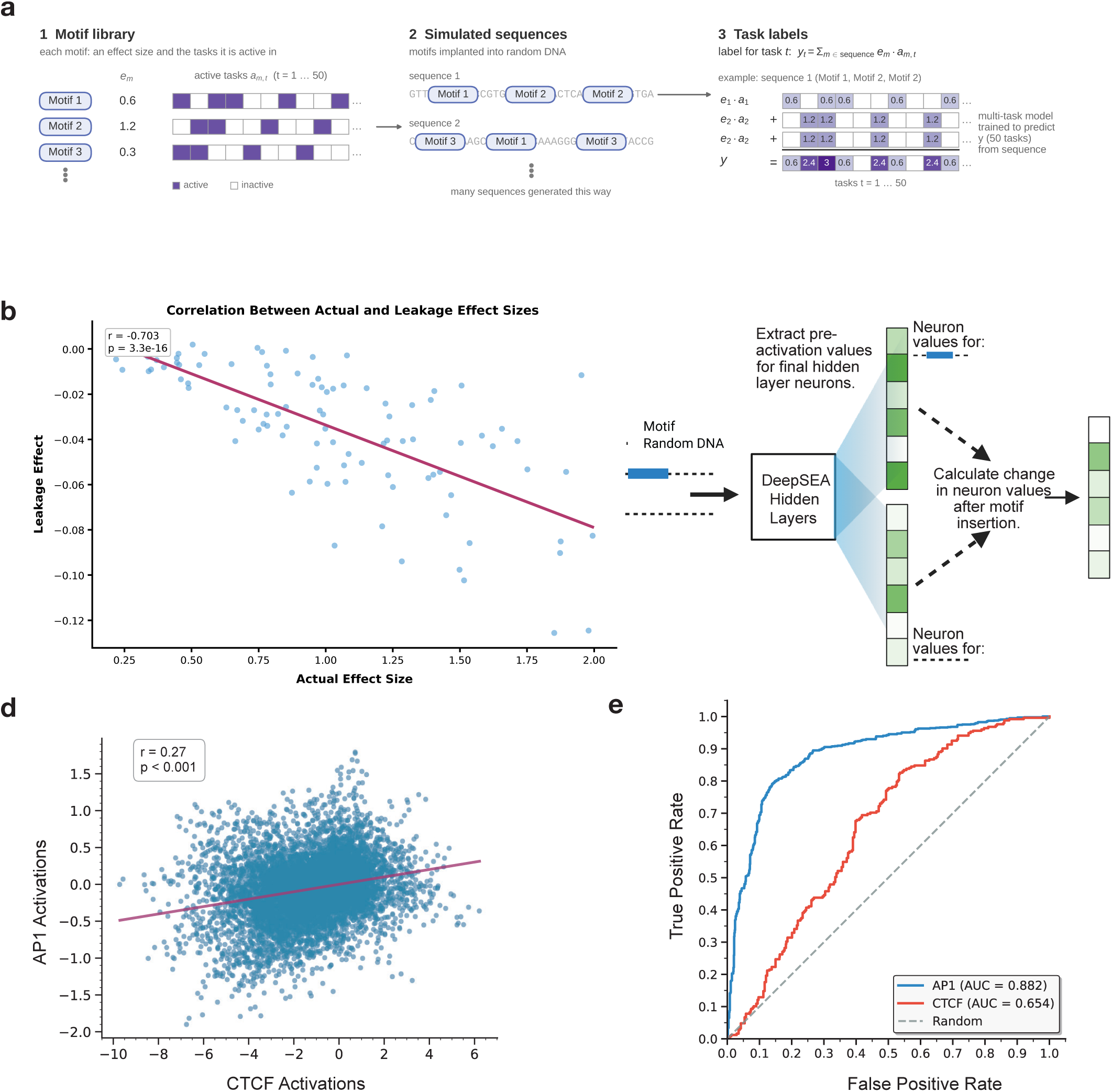
Multitask models learn negative off-target motif effects without locus bias and encode overlapping motif representations. **(a)** Design of the 50-task synthetic ground-truth benchmark. Each of 100 random 10-bp motifs was assigned an effect size eₘ ∈ [0.2, 2.0] and a random subset of active tasks (aₘ,ₜ = 1; zero effect on all other tasks). One to five motifs were sampled into 2,000-bp random DNA sequences (n = 5,000), task labels were set to yₜ = Σ eₘaₘ,ₜ across motifs present in each sequence, and a bias-free additive three-layer CNN was trained to predict all 50 tasks jointly. **(b)** Mean predicted off-task insertion effect (averaged over 100 random 2,000-bp backgrounds across all tasks with aₘ,ₜ = 0) plotted against each motif’s true active-task effect size eₘ (n = 100 motifs; Pearson r = −0.703, P < 0.001). Purple line, ordinary least-squares fit. **(c)** Schematic of hidden-layer activation analysis in pretrained DeepSEA/Beluga. Pre-ReLU activations from the final convolutional layer (640 channels × 106 positions = 67,840 units) are compared before and after inserting a motif at the center of random 2,000-bp DNA sequences. **(d)** Correlation between mean final-layer activation shifts (averaged over 100 random backgrounds) induced by central insertion of an AP-1 consensus motif (y-axis) versus a CTCF consensus motif (x-axis) across all 67,840 channel-by-position units (Pearson r = 0.27, P < 0.001). Purple line, ordinary least-squares fit. **(e)** Receiver operating characteristic (ROC) curves for a binary probe trained on spatially pooled final-layer activations (640 channel averages) to distinguish synthetic AP-1 insertions from random DNA, evaluated on held-out AP-1 sequences (blue; AUC = 0.882, n = 2,000) and zero-shot on CTCF insertions versus random DNA (red; AUC = 0.654, n = 2,000). Dashed line, random classifier.

The CNN accurately recovered motif effect sizes on active tasks (Pearson r = 0.893; Supplementary Fig. 5a) but systematically assigned negative effects on tasks where a motif’s true effect was zero. Moreover, motifs with larger true effects on their active tasks received more strongly negative predictions on their inactive tasks (Pearson r = −0.703, P < 0.001; Fig. 5b). Joint multitask training can therefore induce spurious negative off-target motif effects even in synthetic DNA libraries without genomic locus-selection bias.

Next, to understand why sequence-dissimilar motifs such as CTCF altered the AP-1 counting readout in DeepSEA/Beluga (**Fig. 3b**), we examined how both motifs are represented in the model’s final convolutional layer (640 channels across 106 spatial positions; **Fig. 5c**). Inserting either an AP-1 or a CTCF consensus motif into random 2-kb DNA produced positively correlated activation shifts across all 67,840 channel-by-position units (Pearson r = 0.27, P < 0.001; **Fig. 5d**). To test whether a downstream readout inherits this overlap, we trained a binary probe on spatially pooled final-layer activations to distinguish synthetic AP-1 insertions from pure random DNA. Although the probe accurately detected AP-1 on held-out sequences (AUC = 0.882; **Supplementary Fig. 5b**), it also classified sequences containing only CTCF above chance (AUC = 0.654; **Fig. 5e**).

Together, these results show that multitask training can generate spurious off-target motif effects without genomic locus bias, and that pretrained multitask trunks encode distinct motifs in overlapping internal representations, consistent with distributed coding or feature superposition^66^. Consequently, task readouts trained without explicit off-target constraints readily respond to unrelated motifs. Having established how these spurious motif effects arise and persist, we next asked how they affect model-guided sequence design.

### Model-guided enhancer design exploits spurious off-target repressive motifs to inflate predicted cell-type specificity of accessibility

Cell-type-specific enhancer design typically maximizes a differential objective rewarding high predicted activity in an on-target cell type and low activity in off-target cell types^36^. Because an optimizer selects any sequence edit that widens this margin, spurious off-target repressive motifs offer a ready shortcut. To test whether design algorithms exploit this vulnerability, we used greedy motif insertion in DeepSEA/Beluga to optimize 100 random 2-kb sequences toward a melanocyte-minus-keratinocyte DNase logit difference of 6 using a collection of annotated TF motifs^67^ (**Fig. 6a**).

**Figure 6.**
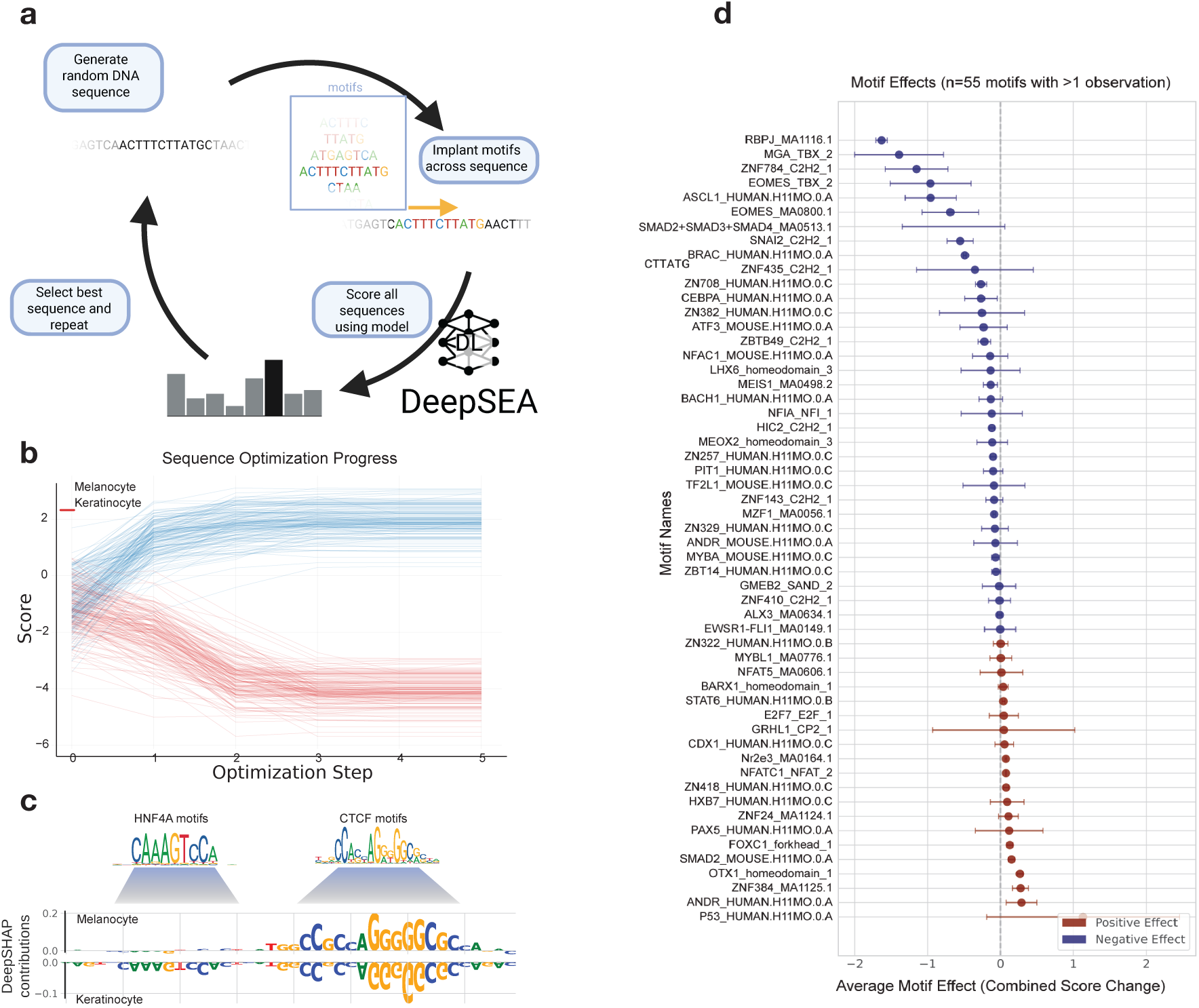
Greedy enhancer design exploits spurious off-target repressive motifs to increase predicted cell-type specificity. **(a)** Schematic of greedy motif-insertion design using DeepSEA/Beluga. Starting from random 2,000-bp DNA sequences, Vierstra archetype consensus motifs were iteratively substituted across the central 200-bp window to drive the predicted melanocyte-minus-keratinocyte pre-sigmoid DNase logit difference toward 6. **(b)** Predicted melanocyte (blue) and keratinocyte (red) pre-sigmoid DNase logits across optimization steps for 100 designed sequences (thin lines, individual designs; thick lines, means; converged trajectories carried forward). **(c)** DeepSHAP nucleotide contribution logos across the edited central region of a representative designed sequence for the on-target melanocyte task (top) and off-target keratinocyte task (bottom), highlighting implanted HNF4A and CTCF motifs that suppress predicted keratinocyte accessibility. **(d)** Mean ± s.d. combined score change (Δmelanocyte + Δkeratinocyte logits per insertion step) across the 55 motif archetypes selected more than once during optimization (blue, positive mean combined change; red, negative mean combined change, indicating motifs selected primarily for off-target keratinocyte suppression).

Across optimization steps, gains in the differential objective were driven jointly by rising melanocyte logits and falling keratinocyte logits (**Fig. 6b**). DeepSHAP attributions on completed designs revealed that motifs such as HNF4A (an endodermal hepatocyte/intestinal factor unexpressed in skin) and CTCF were implanted specifically for their negative contributions to predicted keratinocyte accessibility (**Fig. 6c**). Across all 151 distinct motif archetypes selected during design, 86 (57.0%) exhibited a negative mean combined score change, improving the differential objective predominantly by suppressing predicted keratinocyte accessibility rather than activating melanocyte accessibility (**Fig. 6d** and **Supplementary Fig. 6a-c**).

Although recruiting endogenous repressors is a valid biological strategy for cell-type specificity, unconstrained sequence optimization against a multitask S2O oracle cannot distinguish true biological repression from spurious cross-context shortcuts and systematically exploits both. Auditing individual task trajectories and removing spurious off-target motif sensitivity from the scoring model is therefore critical for reliable sequence design with multitask S2O models.

### ChromBPNet-guided counterfactual fine-tuning suppresses spurious OCT–SOX repression in AlphaGenome

A clear benefit of the multitask training paradigm lies in the size of the available training set: a multitask model can be trained jointly on all available data, whereas single-task models are restricted to much smaller, context-specific training data. This observation motivates developing a strategy to employ a combination of multitask and single-task models while avoiding artifactual motif attributions. Specifically, we investigated whether ChromBPNet could serve as a counterfactual referee to correct AlphaGenome, focusing on eliminating spurious repressive OCT–SOX motif effects in dermal fibroblasts (**Fig. 7a**). Across 300 active dermal-fibroblast enhancers (with chromosomes 8 and 9 excluded from fine-tuning), we paired each unedited sequence with an edited copy carrying four OCT–SOX motifs inserted at ±150 and ±200 bp from the peak center. Keeping AlphaGenome’s shared trunk and all other outputs frozen, we fine-tuned only the 1,538 linear parameters of its dermal-fibroblast 1-bp DNase head. The training objective combined two terms: a fidelity loss matching the frozen model’s base-resolution profile on unedited enhancers, and a gated counterfactual loss penalizing AlphaGenome’s predicted OCT–SOX insertion effect whenever ChromBPNet predicted near-zero change (|log₂FC| < 0.2; 37% of training pairs), while applying no penalty when ChromBPNet predicted a larger change.

**Figure 7.**
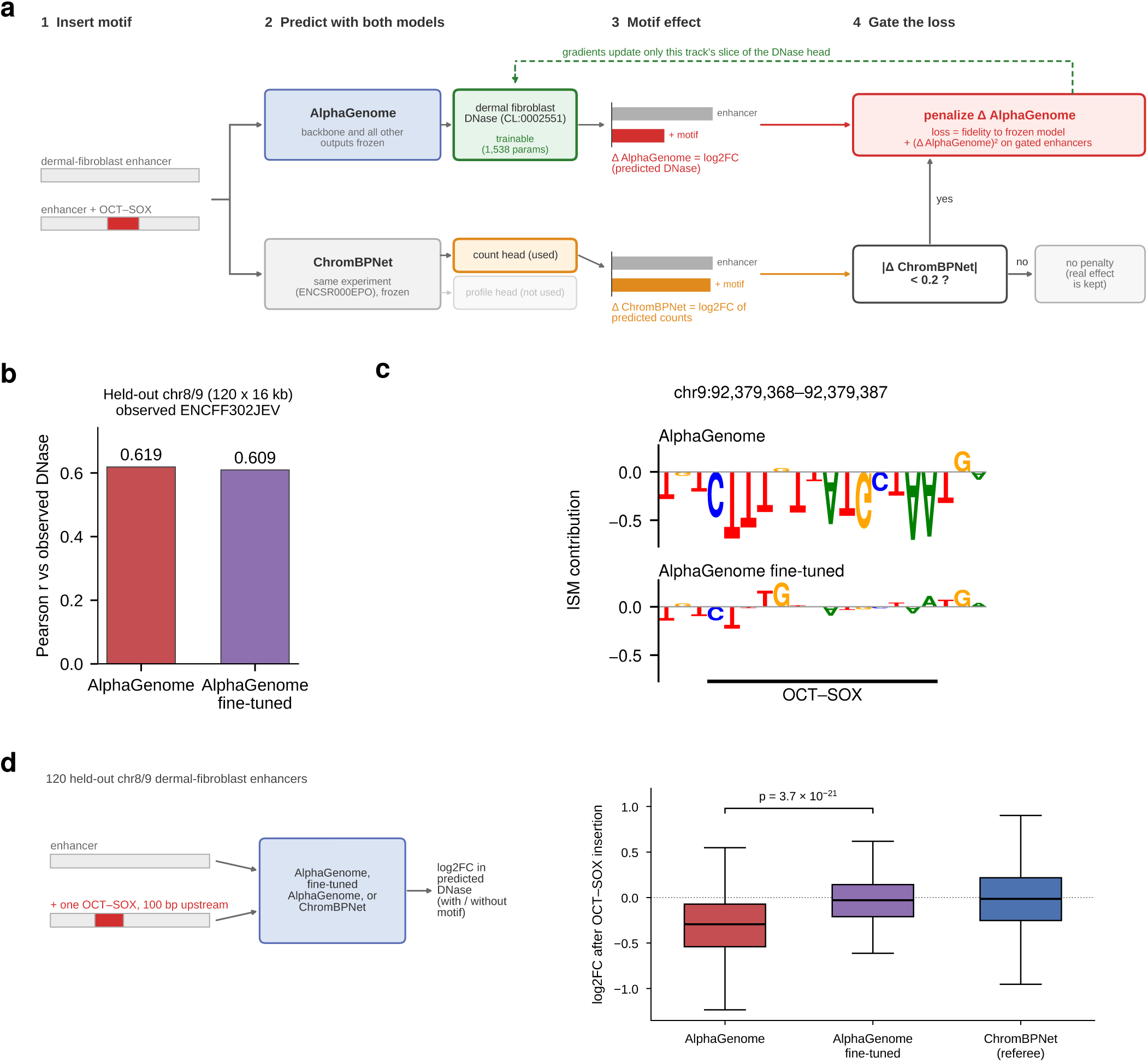
ChromBPNet-guided counterfactual head fine-tuning suppresses spurious OCT–SOX repression in AlphaGenome. **(a)** Schematic of referee-gated head fine-tuning. Across 300 dermal-fibroblast enhancers (ENCODE ENCSR000EPO; chromosomes 8 and 9 excluded from fine-tuning), unedited sequences were paired with edited copies carrying four OCT–SOX motifs at ±150 and ±200 bp and scored by both AlphaGenome (track CL:0002551, full 524,288-bp input) and a frozen matched ChromBPNet referee (trained on ENCSR000EPO). On enhancers where |ChromBPNet log₂FC| < 0.2 (37% of training pairs), AlphaGenome’s squared insertion log₂FC (central 300 bp) was penalized alongside a base-resolution log1p MSE fidelity loss matching the frozen AlphaGenome profile on unedited enhancers, with no experimental DNase labels used. Only the 1,538 linear parameters of the dermal-fibroblast 1-bp DNase head slice were updated while the shared trunk and all other outputs remained frozen. **(b)** Mean Pearson correlation between predicted and observed dermal-fibroblast DNase-seq profiles (ENCFF302JEV) across 16,384-bp windows centered on 120 held-out enhancers on chromosomes 8 and 9 before (r = 0.619) and after (r = 0.609) fine-tuning. **(c)** ISM nucleotide contribution logos (full 524,288-bp input, signal summed over ±500 bp) across an endogenous OCT–SOX match in a held-out chromosome 9 enhancer (chr9:92,379,368–92,379,387) before (top) and after (bottom) fine-tuning. **(d)** Left, schematic of out-of-position evaluation: a single OCT–SOX copy was inserted 100 bp upstream of the peak center (a copy number and position unseen during fine-tuning) across the 120 held-out chr8/9 dermal-fibroblast enhancers. Right, predicted DNase log₂FC after single-copy OCT–SOX insertion for original AlphaGenome (median −0.29; one-sided Wilcoxon versus zero P = 1.8 × 10⁻¹⁴), fine-tuned AlphaGenome (median −0.03; two-sided paired Wilcoxon before versus after fine-tuning P = 3.7 × 10⁻²¹) and the ChromBPNet referee (median −0.01). Boxes show median and IQR; whiskers extend to 1.5 × IQR; dotted line marks zero change.

On 120 held-out enhancers on chromosomes 8 and 9, fine-tuning preserved base-resolution prediction accuracy against observed fibroblast DNase-seq profiles across 16-kb windows (mean Pearson r = 0.619 before versus 0.609 after fine-tuning; **Fig. 7b**). At endogenous OCT–SOX sites on these held-out chromosomes, fine-tuning strongly suppressed the negative ISM attributions assigned by the original head (**Fig. 7c**). Next, to test generalization to an unseen perturbation design, we inserted a single OCT–SOX copy 100 bp upstream of each held-out enhancer center, a copy number and position never used during training. Across all 120 enhancers, AlphaGenome’s predicted repression collapsed to near zero (median log₂FC shifting from −0.29 to −0.03; paired Wilcoxon P = 3.7 × 10⁻²¹), closely matching the ChromBPNet referee (median log₂FC −0.01; **Fig. 7d**).

Because AlphaGenome’s shared trunk remained frozen throughout fine-tuning, suppressing spurious OCT–SOX repression required only reweighting the linear output head. Thus, the pretrained multitask trunk already separates target-cell regulatory features from off-target motifs well enough for a linear readout to distinguish them, showing that spurious motif effects reflect unconstrained readout supervision and can be corrected without retraining the shared trunk.

## Discussion

Across contemporary binary, binned and base-resolution multitask S2O models, high accuracy at held-out loci coexists with widespread, biologically implausible off-target motif effects. Lineage-specific chromatin-opening motifs such as OCT–SOX, AP-1 and HNF4A consistently receive repressive accessibility predictions in cell types where their cognate TFs are silent or inactive, whereas matched single-task ChromBPNet models trained on peaks and GC-matched backgrounds do not. Combining controlled genomic contrasts, synthetic simulations, hidden-layer probing, sequence design and ChromBPNet-guided head fine-tuning, our results reveal a systematic gap between observational locus accuracy and causal validity under motif interventions, and establish a practical strategy to detect and correct cross-context shortcuts.

Whereas synthetic benchmarks measure counterfactual errors against exact ground truth, our genomic analyses rely on well-established biological expectations, such as the absence of OCT4 and SOX2 expression in dermal fibroblasts, and agreement with bias-corrected single-task models rather than direct experimental perturbations. Massively parallel reporter assays or CRISPR motif edits at divergent sequences in fibroblasts and pluripotent cells, paired with TF expression and occupancy profiling, will help separate true biological neutrality from subtle local effects on overlapping binding sites or compositional sequence properties such as GC or dinucleotide content.

### Origins of spurious cross-context motif effects across S2O design axes

Spurious cross-context motif effects represent a biological form of shortcut learning^55–58^ in which bona fide TF motifs, rather than technical artifacts, act as confounders. Because distinct lineages activate largely non-overlapping enhancers, an activating motif in one lineage marks closed regions in contrasting lineages, so observational losses reward using it as a negative predictor even where its cognate TF is absent. Conversely, when tasks share active loci such as housekeeping promoters or co-bound enhancers, a motif causal for one readout can acquire a spurious positive effect on another, consistent with CTCF inflating predicted counts in the DeepSEA/Beluga AP-1 head. Whether an off-target response is spurious thus depends on mismatch with the target cell’s trans-regulatory state rather than effect sign.

This explains why training-locus selection (our fourth design axis) strongly affects even single-task models. Training a single-task fibroblast FOS classifier against hESC OCT4 peaks induced repressive OCT–SOX attributions without an OCT4 head, whereas GC-matched backgrounds eliminated this response. Contiguous genome-wide tiling in Enformer, Borzoi and AlphaGenome similarly includes hundreds of thousands of lineage-restricted elements as low-signal examples for other cell types, and because held-out chromosomes share these sequence–signal correlations, standard cross-validation (∼0.98 AUROC in our FOS benchmark) misses distorted counterfactual motif effects.

Experiment sharing (our second design axis) further shapes this risk. Sharing parameters across mechanistically related assays in one cell type, such as co-binding pluripotency TFs in BPNet^9^, pools readouts within one cellular TF environment, whereas large multitask models span hundreds to thousands of assays across diverse contexts^11,12,14–16^, forcing a single trunk to encode mutually exclusive developmental programs. Even within one cell state, however, motifs affecting TF binding or accessibility need not affect histone marks or transcription identically, warranting counterfactual checks across coupled assays.

Moreover, our synthetic benchmark shows that multitask training induces negative off-target motif effects even in synthetic DNA libraries without locus-selection bias, with stronger on-target motifs receiving more negative predictions on inactive tasks. Optimizing shared layers across tasks with differing signal scales and unconstrained linear readouts can introduce compensatory negative weights on non-target heads even under uniform motif sampling. Varying task diversity, capacity, and loss weighting across controlled synthetic and genomic splits will help separate locus-sampling effects from multitask optimization.

### Shared representations, readout supervision and mechanistic interpretability

Within pretrained multitask trunks, correlated AP-1 and CTCF activation shifts, cross-motif probe transfer, and residual OCT–SOX repression after standard fine-tuning point to overlapping entangled motif representations. This overlap may reflect feature superposition, where capacity-limited layers pack more sparse sequence features than orthogonal dimensions along partially aligned directions^66^, or correlated distributed representations that remain linearly separable.

Our AlphaGenome head-correction experiment shows that trunk overlap does not prevent selective readout: updating only 1,538 linear parameters in the dermal-fibroblast DNase head with the trunk frozen eliminated spurious OCT–SOX repression at unseen insertion positions on held-out chromosomes. AlphaGenome’s trunk thus already linearly separates fibroblast accessibility features from OCT–SOX, indicating that spurious off-target effects persist under standard training and fine-tuning largely because observational labels leave off-target readout directions unconstrained. Broader evaluation of head corrections should also verify base-resolution profile calibration, preserved sensitivity to endogenous regulators such as AP-1, and resistance to shortcut exploitation in sequence design.

Mechanistic interpretability offers a complementary way to refine shared S2O trunks directly. Sparse autoencoders have decomposed internal Borzoi activations into interpretable motif-associated features^68^, and combining them with causal activation interventions^69^ could test whether suppressing off-target motif features removes cross-context leakage across heads simultaneously while preserving on-target syntax.

### Modality-specific motif effect priors and consequences for downstream applications

Computational auditing for spurious non-causal proxy features requires modality-specific biological priors. Chromatin accessibility is tractable because most pioneer and lineage-defining TFs open or maintain chromatin where expressed and have no direct role where absent, making widespread negative predictions a strong indicator of shortcut learning. Auditing must still account for genuine chromatin-closing repressors such as ZEB and SNAI factors^70,71^ (with ZEB1 acting via context-dependent partners^72^), co-expressed paralogs with similar motifs, and narrow steric footprints that locally reduce cleavage within accessible elements.

Directional motif effect priors are far less established for CAGE and RNA-seq, because individual TFs and paralog families can activate or repress different promoters depending on cofactors and enhancer syntax^73^. ZNF143, for instance, promotes accessibility while activating or repressing target genes by context^74^, making expression shortcuts hard to detect from sign alone. Related observational shortcuts arise in RNA splicing, where Liu and colleagues showed that SpliceAI, Pangolin and AlphaGenome rely on exonic CpG density and stop-codon depletion as exon-identity proxies while missing experimental RNA-structure effects^75^. The observation that dedicated single-task splicing models share these errors underscores that while single-task training avoids cross-cell-type leakage, observational training within a single task can still rely on non-causal sequence correlates.

Across counterfactual applications, shortcut risk grows with perturbation scale. At endogenous loci, negative attributions at native OCT–SOX motif sites in fibroblasts show that attribution maps can faithfully reflect model computation while misrepresenting biological regulation. For noncoding variants, single-nucleotide changes that create or disrupt motifs of unexpressed TFs can in principle yield spurious gain- or loss-of-function predictions that distort prioritization and inferred cell-type specificity, although how often this occurs across natural human variants spanning the allele-frequency spectrum remains unknown. Errors become more pronounced in syntax analysis and enhancer design: off-target effects shift baselines in marginalization and epistasis tests, mimicking copy-number, spacing, or cooperative rules, while differential cell-type specificity optimization repeatedly stacks off-target repressive shortcuts such as HNF4A and CTCF in keratinocytes to depress off-target scores via biologically implausible mechanisms.

### Counterfactual auditing and reference-gated mitigation at scale

Single-task models trained on peaks and compositionally matched backgrounds, such as enzyme-bias-corrected ChromBPNet^10^, offer practical references for auditing and correcting multitask S2O models. Even with lower genome-wide accuracy on distal benchmarks than long-context multitask models, a well-calibrated single-task model can reliably evaluate element-level motif perturbations, since broad multitask coverage does not guarantee causal fidelity for specific interventions^40,51,76^. Reliable gating requires verifying across replicate folds that the referee has statistical power to detect known activating and repressive motifs in the target cell type, ensuring that genuine weak effects are not misclassified as neutral.

This approach could scale across TFs and cell types using single-task motif lexicons such as ENCODE GRAMMAR^77^. Scoring motif insertions in endogenous enhancers with multitask models and powered referees can identify discordant motif–context pairs where referee effects fall within a narrow neutrality bound around zero, leaving unconstrained all pairs where referees detect real effects, disagree across folds, or lack power. Gated neutral pairs require no new experimental assays: on gated tracks, the edited sequence inherits the unedited wild-type prediction for total signal and, absent local footprinting, base-resolution profile shape, while biologically active tracks remain unconstrained.

Model distillation provides a natural stage to incorporate such counterfactual pairs at scale. AlphaGenome already trains a student model on ensemble teacher predictions across mutated and augmented sequences^16^, so including referee-gated motif insertions could prevent transferring teacher shortcuts to the student while preserving genuine effects, with evaluation on held-out chromosomes, unseen motif families, and motif combinations needed to verify syntactic generalization. If shared trunk weights are also updated during distillation, then cross-modality effects on histone-mark and RNA heads must be tested explicitly, because unchanged accessibility does not imply unchanged transcription. Constructing referees is hardest for distal gene expression, where single-task models often lack power, so near-zero predictions can reflect insensitivity rather than neutrality, likely requiring combined local accessibility and TF-binding referees, TF expression data and experimental perturbation measurements.

Counterfactual regularization should ultimately complement architectural and experimental advances. Cell-state-conditioned S2O models, including ChromDragoNN, DragoNNFruit, scooby, Corgi and AlphaGenome-2^19–21,23,78^, use explicit cell-state inputs to condition motif effects on trans-regulator availability. Because these models train on observational assays with shared sequence encoders, however, they require the same counterfactual auditing, while avoiding rigid single-TF expression cutoffs that could mask paralog compensation or cooperative pioneer activity, alongside expanding experimental perturbation datasets for direct causal supervision.

As S2O models become central to cis-regulatory code discovery, variant interpretation and synthetic enhancer design, evaluation must move beyond accuracy at unmodified held-out loci to test whether models learn causally coherent motif effects across cell contexts. Pairing multitask S2O models with compositionally matched single-task referees offers a practical path to audit and suppress cross-context shortcuts.

## Author Contributions

KO, SN and AK conceived the study. KO and AK led the design of the experiments, with input from SN, AM, KD, WSN and JS. KO wrote all of the code in the accompanying repository and performed all analyses. SN performed preliminary exploration of spurious feature learning in several S2O models. JS provided reference code, contributed analyses to Fig. 1e–h and helped with early drafts of some sections. KO prepared and finalized all figures. KO and AK wrote the manuscript. KO, SN, AM, KD, WSN, JS and AK reviewed the manuscript and provided feedback.

## Acknowledgements

This work was supported by NIH grants U01HG009431, U01HG012069 and U24HG012343 awarded to AK and R01HG011466 awarded to AK and WSN. KO was supported by NIH training grant T32GM145402 from the National Institute of General Medical Sciences. We would like to thank Alex Tseng for an early discovery of spurious features in S2O models when he was a PhD student in the Kundaje lab. Some of the computing for this project was performed on the Stanford Sherlock cluster. We would like to thank Stanford University and Stanford Research Computing for providing computational resources and support that contributed to these research results.

## Methods

### Models and prediction outputs

We evaluated four multitask sequence models: DeepSEA/Beluga, Enformer, Borzoi and AlphaGenome. DeepSEA/Beluga (2,002 binary chromatin-feature outputs, including 334 DNase tasks; 2,000-bp input)^17^ was run as a PyTorch implementation using the Kipoi DeepSEA/beluga weights^79^. Enformer (human model; 196,608-bp input, 128-bp output bins)^15^ and Borzoi (human fold 0; 524,288-bp input, 32-bp output bins)^14^ were run through gReLU^80^. AlphaGenome v1^16^ (all-folds checkpoint) was run locally with the released JAX model; **Fig. 1a**, **Fig. 1c**, the insertion analyses of **Fig. 2** and the fine-tuning experiment used a PyTorch port of the same all-folds weights (alphagenome-pytorch). AlphaGenome input lengths for each analysis are given below. As single-task references we used pretrained ChromBPNet models^10^ from the ENCODE chromatin accessibility model atlas, each trained on one ENCODE DNase-seq experiment with a separately trained Tn5/DNase bias model; we used the bias-corrected (sequence-only) models, loaded with bpnet-lite (2,114-bp input, 1,000-bp base-resolution output). For TF binding, we used the ENCODE BPNet models^9^ trained on K562 REST ChIP-seq experiments (five cross-validation folds, averaged). All analyses used GRCh38/hg38 coordinates.

Model outputs represent different quantities, and effect sizes were compared only within an output definition. For DeepSEA/Beluga we used the pre-sigmoid logit of each task. For profile-output models, predicted signal was summed over a window centered on the edited or analyzed position: AlphaGenome, ±500 bp (endogenous ablation, **Fig. 1c**), the central 1,024 bp (insertion analyses, **Fig. 2b**), the central 300 bp for fine-tuning and held-out insertion scoring (**Fig. 7a,d**), ±500 bp for the endogenous ISM locus (**Fig. 7c**), or the central 600 bp (REST ChIP-seq; **Supplementary Fig. 2e–g**); Enformer and Borzoi, the central 1,024 bp (8 bins of 128 bp and 32 bins of 32 bp, respectively; **Supplementary Fig. 2a**) or the whole predicted track (**Supplementary Fig. 1a**); ChromBPNet, the predicted total counts over its 1,000-bp output (**Figs. 1c, 2b and 7**). In **Fig. 1a**, AlphaGenome used its full 524,288-bp input for the predicted DNase track and a 2,048-bp input for ISM, with ISM contributions scored on predicted DNase signal summed over the central 2,048 bp.

### Motif resources and genomic motif selection

We scanned GRCh38 with FIMO (MEME suite)^81^. We used the POU5F/NANOG (OCT–SOX) archetype AC0636 from the Vierstra human TF motif clustering^67^ (FIMO default threshold, P < 10⁻⁴; FIMO retained the 66,173 highest-scoring matches, all with P < 6 × 10⁻⁶). We kept matches on the standard chromosomes whose nearest dermal-fibroblast DNase peak summit (ENCODE ENCFF184KAM, experiment ENCSR000EPO) was 200–500 bp away, randomly sampled 1,000 (fixed seed), removed loci with ambiguous bases, and used the first 400. The same 400 sites were scored by AlphaGenome and ChromBPNet.

For the cross-cell-type analyses (**Fig. 1e–h**) we used JASPAR matrices MA0142.1 (Pou5f1::Sox2), MA0476.1 (FOS; AP-1), MA0114.4 (HNF4A) and MA0139.1 (CTCF)^82^, with FIMO’s default threshold (P < 10⁻⁴), on chromosomes 1–22 and X. For each motif, matches were divided into quartiles of FIMO score over all genome-wide matches (quartile 4 = strongest), and 3,000 matches per quartile were sampled (fixed seed).

The example logos in **Fig. 1e–h** were drawn from quartile-4 matches. The endogenous OCT–SOX comparison in **Fig. 1c** used 400 randomly sampled FIMO hits.

### Endogenous motif ablation

For each selected motif instance, we extracted the model’s input window centered on the motif, replaced the motif bases with a shuffled version, and held the surrounding genomic sequence fixed. The original and ablated sequences were scored with the same model output and aggregation window. Effects are signed so that negative values indicate that disrupting the motif increases the predicted signal.

In **Fig. 1c**, the central 14 bp spanning each OCT–SOX match was replaced with one dinucleotide shuffle (tangermeme dinucleotide_shuffle)^83^.

● **AlphaGenome:** PyTorch port; 2,048-bp input; dermal-fibroblast DNase track CL:0002551; predicted signal S summed over ±500 bp around the motif. The effect was log₂[(S_original + 0.001)/(S_ablated + 0.001)].
● **ChromBPNet:** 2,114-bp input; bias-corrected model trained on the same experiment (ENCSR000EPO). The effect used the count head, which predicts the natural log of total counts + 1 over the 1,000-bp output: (ŷ*original − ŷ*ablated)/ln 2, i.e. log₂[(counts_original + 1)/(counts_ablated + 1)].
● Each site contributes one effect (n = 400 sites). The two models received independent shuffle draws of the same 14 bp.

In **Fig. 1e–h**, for each FIMO match, the exact matched span within a 2,000-bp window was replaced with 10 random permutations of its bases (preserving base composition). The effect for each DNase task was the DeepSEA/Beluga pre-sigmoid logit of the original sequence minus the mean logit over the 10 permutations; averaging was done on the logit scale, before any summary. Effects were then averaged over the matches in each quartile for each task. The 10 permutations are repeated controls for one locus, not independent samples. For DeepLIFT/SHAP and ISM, base-level scores were summed over the matched span. For marginalization, the matched span was written into the center of five dinucleotide shuffles of its own 2,000-bp locus, and the effect was the mean logit difference with and without the motif. For the AlphaGenome column of **Supplementary Fig. 1a**, Vierstra-archetype OCT–SOX, HNF4A, AP-1 and CTCF matches were sampled at 200 per score quartile, the central 14 bp of each match were replaced with one dinucleotide shuffle, and the effect for each DNase track was the prediction for the intact minus the ablated sequence; each quartile’s curve was sorted independently.

To summarize off-target magnitudes in **Fig. 1e–h**, we used the quartile-4 mean effect per DNase task. The on-target task was the one with the largest positive effect (iPSC for OCT–SOX, small intestine for HNF4A, IMR-90 for AP-1); off-target tasks were those with effects significantly below zero (FDR < 0.05). Negative effects are expressed as a percentage of the on-target effect, with ranges spanning the four estimators.

### Nucleotide attribution

In silico saturation mutagenesis evaluated substitutions of each base to the three alternative nucleotides and measured the change in the selected output. ChromBPNet analyses used tangermeme saturation_mutagenesis; for DeepSEA/Beluga in **Fig. 1e–h**, ISM and DeepLIFT/SHAP were computed for all 334 DNase tasks at once with an equivalent implementation of tangermeme’s DeepLIFT rules (within 10⁻⁴ of tangermeme deep_lift_shap); Enformer and Borzoi analyses used gReLU. DeepLIFT/SHAP^25,26^ scores were computed with tangermeme deep_lift_shap using 20 dinucleotide-shuffled reference sequences (including the example contribution logos at the top of **Fig. 1e–h**), except for the 334-task quartile summaries in **Fig. 1e–h**, which used 10 shuffled references per locus. Motif-level attribution summaries were obtained by summing base-level scores across the motif span.

### Motif insertion and marginalization

Insertion analyses compared each background sequence with the same sequence after motif insertion. Motifs were written on the forward strand in place of the existing bases, so sequence length was unchanged. Predicted signal S was summed over a window centered on the background, and effects were expressed as log₂ fold changes of the inserted relative to the original sequence, so negative values indicate a decrease after insertion. Where stated, each insertion was repeated with shuffled versions of the motif (random permutations of its bases) at the same positions, to separate motif-specific effects from the general effect of editing the sequence.

For **Fig. 2b** and **Supplementary Fig. 2a**, backgrounds were the 120 dermal-fibroblast DNase peaks (ENCODE ENCFF184KAM, experiment ENCSR000EPO) on chromosomes 1–22 with the highest peak signal, each centered on the peak midpoint; all four models were evaluated on the same 120 sequence pairs. Four copies of the OCT–SOX motif (ATTGTTATGCAAAT) were inserted together, starting 150 and 200 bp on either side of the center, placing them in the peak flanks outside the accessible core. All models read the same ENCODE experiment (ENCSR000EPO): AlphaGenome (full 524,288-bp input; dermal-fibroblast DNase track CL:0002551), Enformer (196,608-bp input) and Borzoi (524,288-bp input) (fibroblast-of-dermis DNase task ENCFF302JEV), and ChromBPNet (2,114-bp input; fold 0 of the model trained on ENCSR000EPO). For AlphaGenome, Enformer and Borzoi, signal S was summed over the central 1,024 bp and the insertion effect was log₂[(S_inserted + 0.001)/(S_original + 0.001)]; for ChromBPNet, it was the difference between count-head outputs divided by ln 2, i.e. log₂[(counts_inserted + 1)/(counts_original + 1)] over the 1,000-bp output. Effects were tested against zero with two-sided Wilcoxon signed-rank tests (n = 120 enhancers), and each multitask model was compared with ChromBPNet by a two-sided paired Wilcoxon signed-rank test on the same enhancers. For **Supplementary Fig. 2b–d**, every DNase and ATAC track of AlphaGenome (16,384-bp input), Enformer and Borzoi was scored on the 30 highest-signal cardiac-fibroblast DNase peaks (ENCODE ENCSR000ENH) carrying zero to eight cumulative OCT–SOX insertions (±150, ±200, ±250 and ±300 bp), or the same insertions of one shuffled motif, with signal summed over ±500 bp. For each track, log₂ signal was regressed on the number of insertions, and the difference between the real and shuffled slopes was tested with a two-sided t-test. Points are colored by Benjamini–Hochberg q < 0.05; the vertical axis shows unadjusted −log₁₀ P.

For **Fig. 2c,d**, OCT–SOX was inserted cumulatively at −150, +150, −200 and +200 bp (one to four copies) into the dermal-fibroblast enhancer at chr8:104,659,200–104,660,200 (1,000-bp window). We plotted the AlphaGenome CL:0002551 predicted profile (16,384-bp input; ±500 bp shown) and the ChromBPNet expected counts per base over its 1,000-bp output.

### Matched ChromBPNet controls

As single-task references we used pretrained ChromBPNet models from the ENCODE chromatin accessibility model atlas, rather than training new models. All fibroblast comparisons used a single ChromBPNet model (fold 0) trained on ENCODE DNase-seq experiment ENCSR000EPO (fibroblast of dermis, female adult). The fibroblast DNase outputs of all three multitask models were trained on this same experiment:

**Enformer and Borzoi:** their fibroblast DNase task was trained on ENCFF302JEV, a signal file from ENCSR000EPO. **AlphaGenome:** its dermal-fibroblast DNase track (CL:0002551) corresponds to ENCSR000EPO.

ChromBPNet, Enformer, Borzoi and AlphaGenome were therefore all trained on the same experiment, and one reference model is matched to all three multitask models.

ChromBPNet was used as the reference for endogenous OCT–SOX ablation (**Fig. 1c**), OCT–SOX insertion (**Fig. 2b–d** and **Supplementary Fig. 2a**) and the gate in the fine-tuning experiment (**Fig. 7**). In each case it was evaluated on the same loci and edit positions as the corresponding multitask model, using the readouts described above. Because ChromBPNet pairs single-task training with a 2,114-bp local input window, GC-matched negative sampling and explicit enzyme-bias factorization, these comparisons evaluate a matched single-task reference against the multitask tracks, while the controlled CNN experiments below isolate locus selection and joint supervision directly.

### REST ChIP-seq insertion analysis

For **Supplementary Fig. 2e–g**, we tested whether unrelated TF motifs alter predicted REST occupancy in AlphaGenome’s K562 REST ChIP-seq tracks (ENCODE ENCSR137ZMQ and ENCSR054JMQ, averaged) and in matched single-task BPNet models trained on the same experiments. Backgrounds were random DNA sequences with the REST motif at the center. NRF1, YY1, MYC/MAX E-box or CTCF motifs were each inserted twice, at −120 and +120 bp, and three shuffled versions of each motif served as controls. Effects were computed as log₂ fold changes in predicted REST signal over the central 600 bp relative to the background containing only the REST motif; for AlphaGenome, the three shuffled-motif signals were averaged before taking the logarithm. For each motif, real- and shuffled-motif effects were compared across backgrounds with a two-sided paired Wilcoxon signed-rank test, without correction for multiple testing. Comparisons between AlphaGenome and BPNet were based on effect sizes. Nucleotide contributions were computed by ISM, and predicted REST profiles were averaged across backgrounds. AlphaGenome used a 16,384-bp input and 12 backgrounds. BPNet models were obtained from ENCODE, predictions were averaged over five folds, and 256 backgrounds were used.

### Controlled locus-selection experiments

We used ENCODE FOS ChIP-seq peaks from IMR-90 fibroblasts (ENCSR124AIG) and POU5F1/OCT4 ChIP-seq peaks from H1 human embryonic stem cells (ENCSR000BMU). Peaks from both experiments were merged and resized to 300 bp around their centers, and each region was labeled by its overlap with each peak set. Background regions were GC-matched negatives for each experiment. Sequences were one-hot encoded and randomly split into training (64%), validation (16%) and test (20%) sets.

Models were implemented in PyTorch. Each model had an initial convolution (128 filters, width 17), two convolutional blocks (128 filters, width 17, ReLU and max pooling of width 2), and two fully connected layers of 100 units with ReLU. The output was one logit per task. Training minimized binary cross-entropy on the logits (BCEWithLogitsLoss, averaged over examples and tasks) using Adam with a learning rate of 0.001 and a batch size of 64 for five epochs. The final-epoch weights were used.

We compared three training schemes. The multitask model predicted FOS and OCT4 on the union of the two peak sets plus background regions. The union-trained single-task model predicted FOS on the same regions, so OCT4-only peaks served as negatives. The standard single-task model predicted FOS using FOS peaks as positives and GC-matched background regions (10% of the number of FOS peaks) as negatives. For **Fig. 4c** and **Supplementary Fig. 4d,e**, background regions were added to the multitask and union-trained single-task models at 0%, 20%, 40% and 60% of the number of peaks. Classification performance was measured as the area under the ROC curve for FOS on the test set. To measure OCT–SOX effects, we inserted the OCT–SOX motif at the center of 1,000 300-bp background sequences sampled from the background pool (not excluded from training) and computed the change in the FOS logit (inserted minus original). The same 1,000 sequences were scored by every fit, so the single-task and multitask effects are measured on identical sequences. Training backgrounds are drawn from the same pool, so at seed 0 all 1,000 also appear in training, whereas at the remaining seeds the overlap is at the chance rate (5.5%, 11.9% and 16.6% at background proportions of 20%, 40% and 60%). Nucleotide contributions were computed by ISM in **Fig. 4a** (and **Supplementary Fig. 4g**) and by DeepSHAP in **Supplementary Fig. 4a–c** (chr10:76,103,203–76,103,503); **Supplementary Fig. 4a,b** used the multitask model trained without added background. TF-MoDISco (**Fig. 4b**)^30^ was run on gradient × input contribution scores of the FOS output logit, computed with a TensorFlow/Keras implementation of the three training schemes. Asterisks in **Fig. 4c** denote two-sided Mann–Whitney U tests comparing the single-task and multitask distributions at each background fraction, Benjamini–Hochberg-corrected across the four fractions.

### Adaptation of the FOS output head

We started from the FOS/OCT4 multitask model trained on the union of FOS and OCT4 peaks with background regions at 20% of the number of peaks, as described above. A new FOS output was added by expanding the final linear layer from two to three outputs. The existing FOS and OCT4 output weights were copied unchanged, and the new output was initialized with PyTorch’s default initialization. The model was then fine-tuned end to end, with all parameters trainable. The loss was binary cross-entropy on the logit of the new output only, so the original FOS and OCT4 outputs did not contribute to the objective. Fine-tuning used all FOS peaks as positives and an equal number of GC-matched background regions as negatives, randomly split into training (80%) and validation (20%) sets. Training used Adam with a learning rate of 0.0001 and a batch size of 64 for eight epochs. No early stopping was applied, and the final-epoch weights were used. As a reference, a single-task FOS model was trained from scratch with the same architecture and procedure, using FOS peaks as positives and GC-matched background regions (10% of the number of FOS peaks) as negatives, so that no OCT4-only peaks entered its training set. This is the standard single-task model of Fig. 4a, not the union-trained single-task model plotted in Fig. 4c; the latter uses OCT4-only peaks as negatives, which is why it retains a negative OCT–SOX effect while this reference does not. Both were evaluated on 1,000 GC-matched background sequences using the final-epoch weights. Motif responses were measured by inserting the OCT–SOX or AP-1 motif at the center of 1,000 GC-matched 300-bp background sequences and computing the change in each output’s logit (inserted minus original). Responses were tested against zero with Wilcoxon signed-rank tests: one-sided (greater than zero) for OCT–SOX on the original OCT4 output and for AP-1 on the new FOS output, and two-sided for OCT–SOX on the new FOS output and on the single-task model. ISM contributions were computed for each output and averaged over 24 motif-inserted backgrounds. Classification performance of the new output was measured by the area under the ROC curve on 800 FOS peaks and 800 background regions drawn from the fine-tuning data (not held out), and that of the single-task reference model on its own held-out test split (FOS peaks plus GC-matched background regions).

### Synthetic AP-1 counting task

We added a counting output to DeepSEA/Beluga by appending one output unit to its final linear layer. This unit is a linear readout of the 2,003-unit penultimate representation (after ReLU), initialized with Xavier-uniform weights and zero bias, with no output activation. All other layers of the pretrained model were frozen, and only the final linear layer was passed to the optimizer; the model was kept in training mode, so its dropout layers were active during training. Because the loss depends only on the counting output, only the weights of the new unit (2,003 weights and one bias) were updated. Training sequences were uniformly random 2-kb sequences into which zero to five copies of the AP-1 consensus ATGAGTCAC were inserted on the forward strand, replacing the existing bases. The copy number was drawn uniformly from 0–5, and start positions were drawn uniformly without overlap between copies. The label was the number of inserted copies. Incidental AP-1 matches in the random background were not removed or counted; a 9-bp exact match is expected on either strand of about 1.5% of 2-kb random sequences. Each epoch used 5,000 training and 1,000 validation sequences. Copy numbers and positions came from generators seeded with 42 and 123, but the random backgrounds were regenerated without a fixed seed each time a sequence was drawn, so each epoch saw new sequences. Training minimized mean squared error between the count and the prediction after a ReLU, using Adam with a learning rate of 0.0001 and a batch size of 32 for five epochs. No early stopping was used, and the final-epoch weights were kept. Accuracy was summarized as the Pearson correlation between the raw (pre-ReLU) prediction and the inserted count on 1,000 synthetic sequences generated with seed 42, which share copy numbers and positions with the first 1,000 training draws but have new random backgrounds.

For the cross-motif tests, we generated 100 random 2-kb backgrounds, each containing two AP-1 copies inserted at fixed start positions of 500 and 1,500 bp. The same 100 backgrounds were used for every test motif. Each test motif was inserted once, as a consensus sequence on the forward strand, starting at position 1,000, which does not overlap either AP-1 copy. The effect was the count prediction after insertion minus the prediction before insertion. The 37 test motifs were consensus sequences from the Vierstra archetype collection selected for dissimilarity to AP-1 (fuzzy partial-match ratio below 50 relative to ATGAGTCAC); the full list is provided with the code. For each motif, the 100 prediction changes were tested against zero with a two-sided Wilcoxon signed-rank test, and P values were corrected across the 37 motifs with the Benjamini–Hochberg procedure (FDR < 0.05). DeepLIFT/SHAP profiles for the counting output illustrate responses to AP-1 (one sequence with two AP-1 copies; **Fig. 3c**) and to selected test motifs (averaged over the 100 backgrounds; **Fig. 3d–g**).

### Synthetic multitask simulation

We generated 100 motifs as uniformly random 10-bp sequences and defined 50 synthetic tasks. Each motif was assigned an effect size drawn uniformly from 0.2 to 2.0. It was assigned a set of active tasks by drawing an activity probability p uniformly from 0.05 to 0.4, drawing the number of active tasks from a binomial distribution with 50 trials and probability p, and choosing that many tasks uniformly without replacement. A motif had the same effect on each of its active tasks and zero effect on all other tasks. Each example was a uniformly random 2-kb sequence into which one to five motifs (number drawn uniformly) were inserted on the forward strand at uniformly random positions. Motifs were drawn with replacement, and positions were not constrained to be non-overlapping, so a later insertion could overwrite part of an earlier one; under this sampling scheme 1.3% of insertions overlap a later one, and 3.7% of sequences contain at least one such overlap. Each task’s label was the sum of the effect sizes of the inserted motifs active in that task. We generated 5,000 examples and split them randomly into training (70%), validation (15%) and test (15%) sets, placing the model in the data-limited regime that genomic training sets occupy.

The model was an additive CNN with three convolutional layers (320, 480 and 960 filters of width 8, same padding, no bias, ReLU), followed by a width-1 convolution to 50 outputs whose values were summed over positions to give one prediction per task. It was trained with mean squared error over all tasks using Adam with a learning rate of 0.0001 and a batch size of 32 for up to 600 epochs, with early stopping when validation loss had not improved for 46 epochs; the weights from the epoch with the lowest validation loss were used. Motif and background sequences were generated without a fixed seed, the data split used a fixed seed (42), and three models were trained with different seeds.

To evaluate each motif, we inserted it at the center of 100 uniformly random 2-kb sequences and computed the change in each task’s prediction (inserted minus original), averaged over the 100 sequences. For each motif, the predicted effect (**Supplementary Fig. 5a**) was the unweighted mean of this change over its active tasks. The off-task effect (**Fig. 5b**) was the unweighted mean over the tasks on which its assigned effect was zero. Each motif contributes one point, and Pearson correlations with the assigned effect size were computed across the 100 motifs.

### Hidden activations and motif probes

We analyzed the output of the last convolutional layer of DeepSEA/Beluga (model.0.14; 640 filters), taken before its ReLU. For a 2,000-bp input this layer produces 640 channels at 106 positions, or 67,840 values per sequence. For **Fig. 5c,d**, we generated 100 uniformly random 2-kb sequences and inserted either the AP-1 consensus (ATGAGTCAC) or the CTCF-family archetype consensus (GCCGCCAGGGGGCGCCG; the consensus of the HOCOMOCO v11 matrix CTCFL_HUMAN.H11MO.0.A, which is the seed motif of its Vierstra archetype cluster and a CTCF paralogue rather than CTCF itself^84^) at the sequence center on the forward strand, replacing the existing bases. For each sequence and motif, the activation change was the edited activation minus the activation of the same background without the motif, computed separately for each of the 67,840 channel-by-position values. Changes were first averaged over the 100 backgrounds, giving one AP-1 and one CTCF response per value. The Pearson correlation between these two response vectors was then computed across the 67,840 values.

For **Fig. 5e** and **Supplementary Fig. 5b**, we trained a probe on the frozen activations of the same layer. The probe averaged each of the 640 channels over positions and passed the result through a fully connected layer of 256 units with ReLU and dropout (0.3), followed by a single output logit. The DeepSEA/Beluga weights were not updated. Training data consisted of 14,000 synthetic 2-kb sequences, regenerated each time they were drawn: half contained one AP-1 consensus at a uniformly random position, and half contained no inserted motif. Sequences were split at random into training (10,000), validation (2,000) and test (2,000) sets, so the test set was approximately balanced. The probe was trained with binary cross-entropy on the logit using Adam with a learning rate of 0.001 and a batch size of 32 for up to 20 epochs. Training stopped early if validation AUC did not improve for five epochs, and the weights with the highest validation AUC were kept. We report the AUC on the AP-1 test set and on a separate set of 2,000 balanced sequences containing one CTCF consensus or no inserted motif, evaluated with the same probe without retraining.

### Greedy regulatory sequence design

We designed sequences predicted to be accessible in melanocytes but not in keratinocytes, using Beluga’s melanocyte DNase task (index 1383) as the on-target output and its keratinocyte DNase task (index 1367) as the off-target output. Each design started from an independent uniform random 2,000 bp sequence, Beluga’s native input length. Candidates were the Vierstra archetype consensus sequences (6–24 bp), used as forward-strand consensus strings. At each step we tried every candidate at every start position from 900 to 1,099, the central 200 bp that Beluga’s output bin covers, substituting the motif for the bases it covers, and kept the one that most reduced the squared error between the on-target-minus-off-target prediction difference and a target of 6 on the pre-sigmoid scale. Later substitutions could overwrite earlier ones. Optimization ran until no substitution improved the objective by more than 10⁻³, requiring two to five substitutions per design (median four). The motif-level summaries in Fig. 6d and Supplementary Fig. 6a–c pool a larger set of design runs than the 100 sequences shown in Fig. 6b; across that set, optimization selected 151 distinct motif archetypes, of which 55 were inserted more than once.

**Figure 6b** shows individual and mean on- and off-target logit trajectories across optimization steps for the 100 designs, carrying the final score forward for trajectories that converged early. For each substitution event, we recorded the step-wise change in both logits (Δmelanocyte and Δkeratinocyte); the combined score change was defined as Δmelanocyte + Δkeratinocyte, which is negative when off-target keratinocyte suppression exceeds on-target melanocyte activation. **Figure 6d** displays the mean and standard deviation of the combined score change across the 55 archetypes selected more than once, and **Supplementary Fig. 6a,b** summarizes all 151 selected archetypes, of which 86 (57.0%) had a negative mean combined score change and 65 (43.0%) had a positive mean. We report means and standard deviations without a significance test, since events within a design are sequential and not independent.

For the attribution panel we took a completed design containing HNF4A and CTCF substitutions, computed DeepSHAP attributions for the melanocyte and keratinocyte tasks separately, and plotted contribution logos over the substituted region.

### ChromBPNet-gated correction of AlphaGenome

We fine-tuned AlphaGenome’s dermal-fibroblast DNase track (CL:0002551; ENCSR000EPO) using the PyTorch port of the all-folds v1 weights (alphagenome-pytorch 0.1.dev34) at the full 524,288-bp input. The pretrained ChromBPNet model trained on the same experiment (ENCSR000EPO) served as a fixed reference. Only this track’s slice of the 1-bp-resolution DNase output head was trainable: a 1,536-dimensional weight vector, a bias and a residual scale, giving 1,538 parameters. The trunk, all other tracks and heads, and ChromBPNet were frozen. The head acts on each position independently, so we computed trunk embeddings once per sequence and cached them (float16), then trained the head on these cached embeddings.

Enhancers were ENCSR000EPO DNase peaks (ENCFF184KAM) on chromosomes 1–22, ranked by peak signal, with each input window centered on the peak midpoint. Peaks with non-ACGT bases within 1 kb of the center were skipped. Training used the 300 highest-signal peaks outside chromosomes 8 and 9. Evaluation used the 120 highest-signal peaks on chromosomes 8 and 9 (68 and 52, respectively). For training, each enhancer E was paired with an edited sequence E′ that carried four copies of the OCT–SOX consensus (ATTGTTATGCAAAT), written on the forward strand at −150, +150, −200 and +200 bp from the center and replacing the existing bases.

For both models, the insertion effect was the log2 fold change in predicted accessibility, Δ = log2[A(E′)/A(E)], where A is the model’s predicted total accessibility around the enhancer center. A therefore has the same meaning in both models, and Δ is unitless, so effects are on the same scale even though the two models output signal in different units. Each model’s A was taken from its native readout. For AlphaGenome, A was the predicted DNase signal summed over the central 300 bp, with a pseudocount of 10⁻³ to avoid division by zero. For ChromBPNet (2,114-bp input centered on the same midpoint), A was the total predicted counts over its 1,000-bp output window. ChromBPNet’s count head directly predicts the natural logarithm of total counts + 1, so Δ is the difference between the count-head outputs for E′ and E, divided by ln 2 to convert from natural log to log2. A pair was gated (g = 1) when ChromBPNet’s |Δ| was below 0.2, meaning the reference predicted a change in total accessibility of less than about 15%. Pairs outside the gate were excluded from the penalty rather than assigned a target.

The loss combined two terms with equal weight, L = L_fid + L_gate. L_fid kept the fine-tuned head close to the original on unedited sequence: it was the mean squared difference between log1p-transformed fine-tuned and original predictions, per base pair, over the central 300 bp of each unedited enhancer. L_gate drove AlphaGenome’s insertion effect toward zero on gated pairs: it was the sum of Δ_AG² over the gated pairs in each batch divided by the number of gated pairs plus one, so it stayed defined for batches containing none. Because the penalty is squared, effects of either sign were penalized equally. No experimental signal was used during fine-tuning. We trained with Adam (learning rate 2 × 10⁻³, no schedule) for 300 steps of 8 enhancers, sampled uniformly with replacement. There was no early stopping, and the final weights were used. We performed a single run with random seed 0.

All evaluations used the 120 enhancers on chromosomes 8 and 9. Chromosomes 8 and 9 were excluded from fine-tuning only; the all-folds AlphaGenome checkpoint does not hold them out. For the insertion analysis (**Fig. 7d**), a single OCT–SOX copy was written 100 bp upstream of the center, a position not used during training. Effects for the original AlphaGenome head, the fine-tuned head and ChromBPNet were computed as above. The original AlphaGenome effects were tested against zero with a one-sided Wilcoxon signed-rank test (alternative: less than zero). Effects before and after fine-tuning were compared with a two-sided paired Wilcoxon signed-rank test (n = 120). For genomic fidelity (**Fig. 7b**), we predicted the 1-bp profile over a 16,384-bp window centered on each enhancer. We computed the Pearson correlation with observed ENCFF302JEV signal over the same window, setting missing values to zero, and averaged the correlations across the 120 windows. For **Fig. 7c** (chr9:92,379,368–92,379,387), the example site was selected from the FIMO OCT–SOX matches (AC0636) on chromosomes 8 and 9 within 500 bp of a dermal-fibroblast DNase summit, as one at which ablating the motif (five dinucleotide shuffles of its central 14 bp) increased the original model’s prediction. ISM substituted each base of the 14-bp motif ±3 bp with each nucleotide at the full 524,288-bp input. The readout A was the predicted signal summed over ±500 bp around the motif, from the original and fine-tuned heads. Contributions were log2 A for the reference base minus the mean of log2 A over the four bases, with minus-strand matches shown in motif orientation. In **Fig. 7d**, boxes show the median and interquartile range, with whiskers extending to 1.5 times the interquartile range.

## Statistical analysis

Motif effects were tested as paired comparisons between each sequence and its edited version. The unit of observation was the genomic site (**Fig. 1c**, n = 400), enhancer (**Fig. 2b**, **Supplementary Fig. 2a** and **Fig. 7d**, n = 120), random background (**Fig. 3**, n = 100; **Supplementary Fig. 2e**, n = 12 for AlphaGenome and 256 for BPNet; **Fig. 4c** and **Supplementary Fig. 4h**, n = 1,000) or synthetic motif (**Fig. 5b**, n = 100). Shuffled versions of a motif or locus were averaged as controls for that observation, not counted as independent samples. Effects were tested with Wilcoxon signed-rank tests, two-sided unless stated (one-sided in **Fig. 1c** and for the original head in **Fig. 7d**). **Fig. 4c** used two-sided Mann–Whitney U tests. Benjamini–Hochberg correction was applied across the 334 tasks in **Fig. 1e–h**, the 37 motifs in **Fig. 3**, the four background fractions in **Fig. 4c** and the tracks of each model in **Supplementary Fig. 2b–d**. The volcano plots show unadjusted P values, with points colored by q < 0.05. Asterisks denote P < 0.05 (*), < 0.01 (**) and < 0.001 (***); the single asterisk in Fig. 1c marks P < 0.05 for the one-sided test, and the exact P value is given in the legend.

## Data availability

All data analyzed in this study are publicly available. DNase-seq data for fibroblast of dermis (ENCODE ENCSR000EPO; peaks ENCFF184KAM, signal ENCFF302JEV) and cardiac fibroblast (ENCSR000ENH; peaks ENCFF942AKV), and ChIP-seq data for FOS in IMR-90 cells (ENCSR124AIG), POU5F1 in H1 cells (ENCSR000BMU) and REST in K562 cells (ENCSR137ZMQ, ENCSR054JMQ) were obtained from the ENCODE portal^85^ (https://www.encodeproject.org). All analyses used the GRCh38 (hg38) reference genome. Motifs were obtained from JASPAR (MA0142.1, MA0476.1, MA0114.4 and MA0139.1; JASPAR 2022 CORE vertebrates) and from the Vierstra motif clustering (v1.0 and v2.0beta, archetype AC0636; https://www.vierstra.org/resources/motif_clustering).

We used the following pretrained models:

● DeepSEA/Beluga: Kipoi model DeepSEA/beluga (https://kipoi.org/models/DeepSEA/beluga/).
● Enformer and Borzoi: gReLU model zoo (https://github.com/Genentech/gReLU).
● AlphaGenome v1: Google DeepMind (https://github.com/google-deepmind/alphagenome). The all-folds weights are access-restricted (https://huggingface.co/google/alphagenome-all-folds); **Supplementary Fig. 1a** used the AlphaGenome API.
● AlphaGenome PyTorch port: https://huggingface.co/gtca/alphagenome_pytorch.
● ENCODE BPNet models for K562 REST ChIP-seq: ENCSR831SVZ and ENCSR759WXZ (corresponding to experiments ENCSR137ZMQ and ENCSR054JMQ).

## Code availability

The following are provided in the code repository (https://github.com/kundajelab/feature_leakage_repro; the figures in this manuscript were produced at commit 371f7ce) and archived at Zenodo (https://doi.org/10.5281/zenodo.24958273):

● the ChromBPNet model for ENCSR000EPO;
● the processed FOS and POU5F1 peak sets and GC-matched background regions used in **Fig. 4**;
● the motif consensus table;
● the fine-tuned AlphaGenome output head (**Fig. 7**).

All other data, including genome-wide motif scans, synthetic sequences, insertion and ablation sets, and the models trained for **Figs. 3–5**, are generated by the scripts in the repository. A full list of resources with accessions and download links is provided in data/data_availability.xlsx.

## Supplementary Figures

**Supplementary Figure 1.**
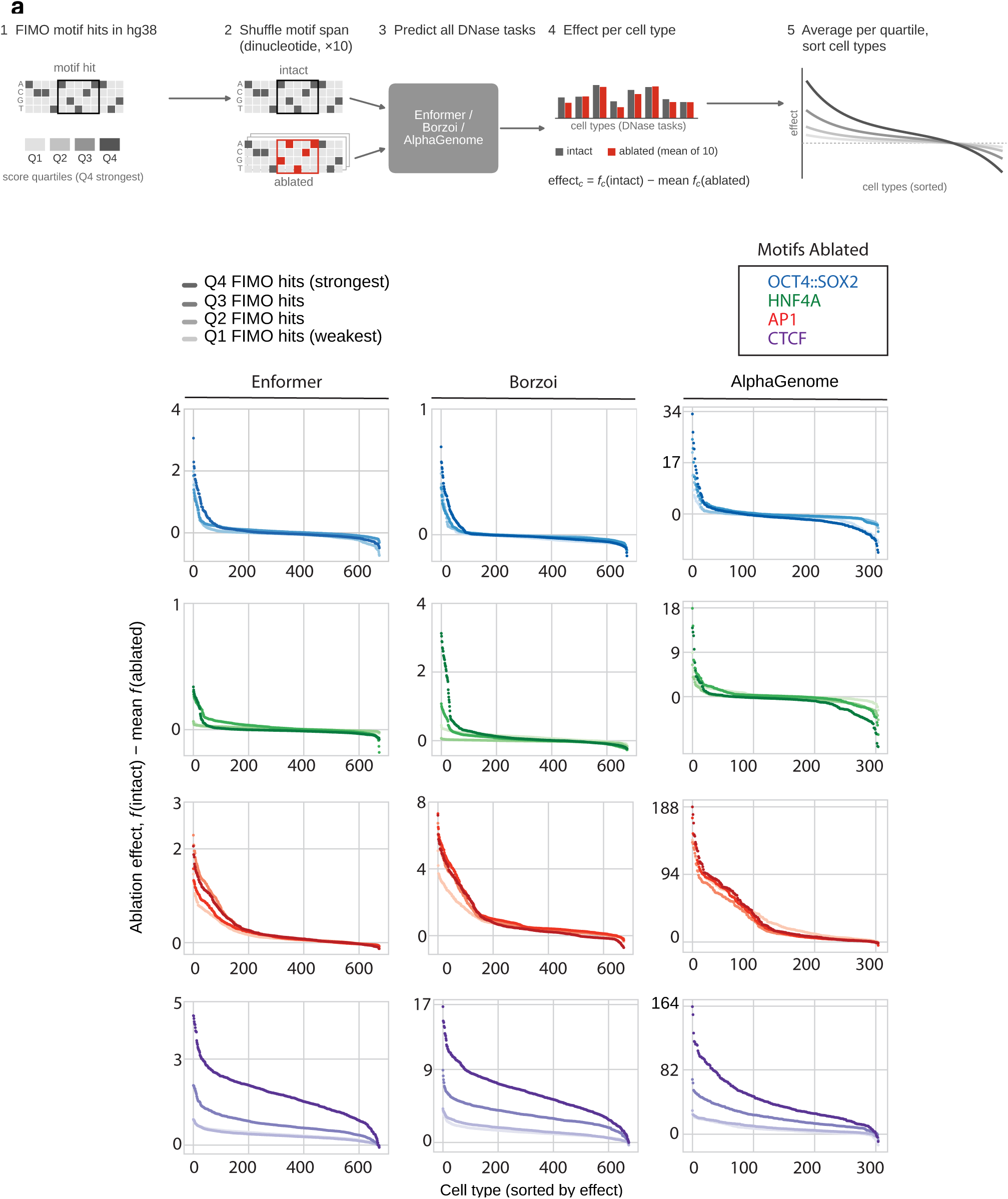
Endogenous motif ablation effects across long-context multitask models and transcription factors. **(a)** Top, schematic of genome-wide motif ablation across DNase tracks. GRCh38 FIMO matches for each motif were stratified into genome-wide motif-score quartiles (Q1 weakest to Q4 strongest), ablated by dinucleotide shuffling of the motif span, and scored across all DNase tasks in Enformer, Borzoi (3,000 JASPAR FIMO hits per quartile, 10 shuffles per hit) and AlphaGenome (200 Vierstra-archetype hits per quartile, central 14 bp replaced by a single dinucleotide shuffle). Bottom, mean ablation effect (f(intact) − mean f(ablated)) per DNase task (x-axis, sorted independently per quartile) across Enformer, Borzoi and AlphaGenome (columns) for OCT–SOX, HNF4A, AP-1 and CTCF (rows; darker shades indicate stronger quartiles).

**Supplementary Figure 2.**
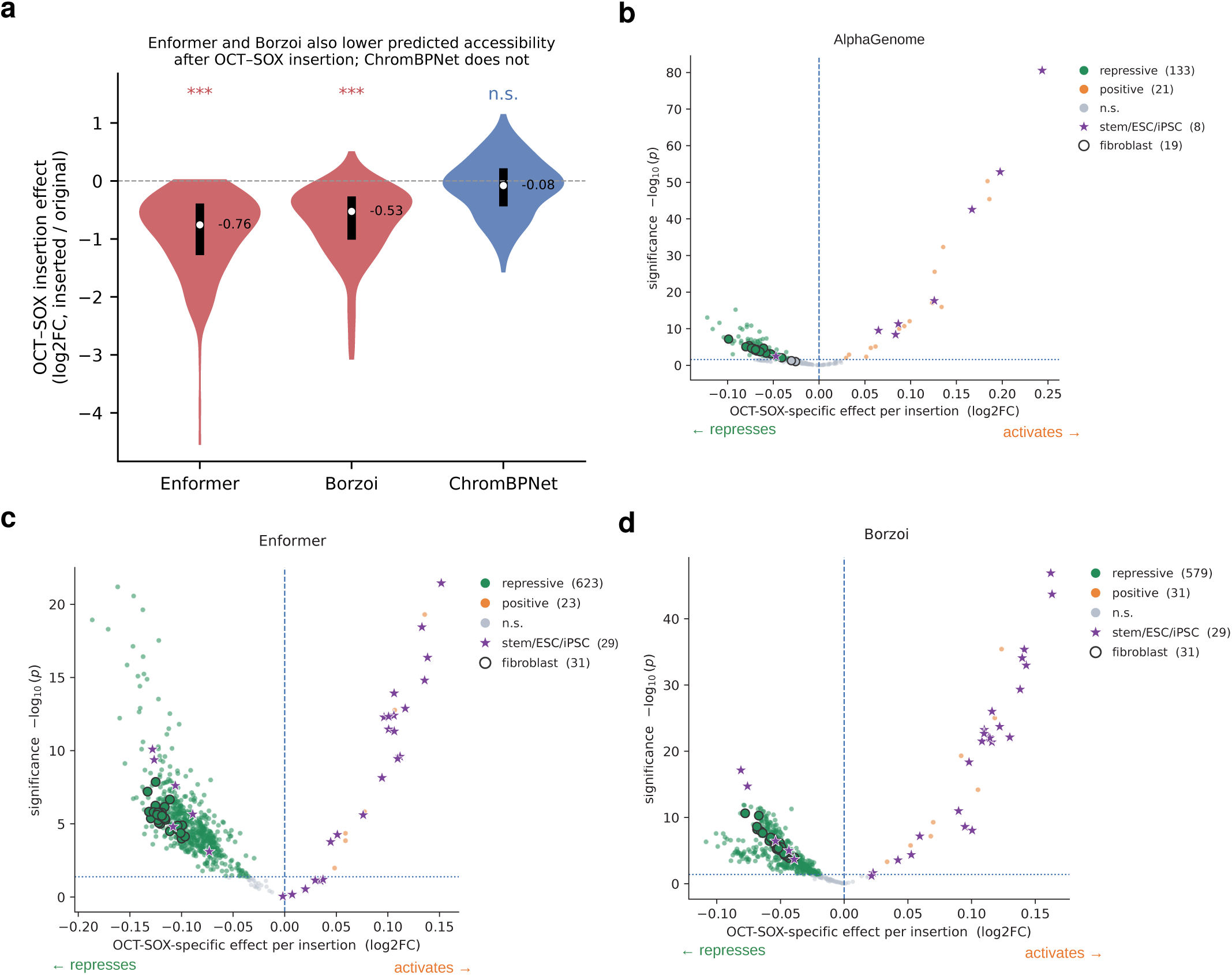
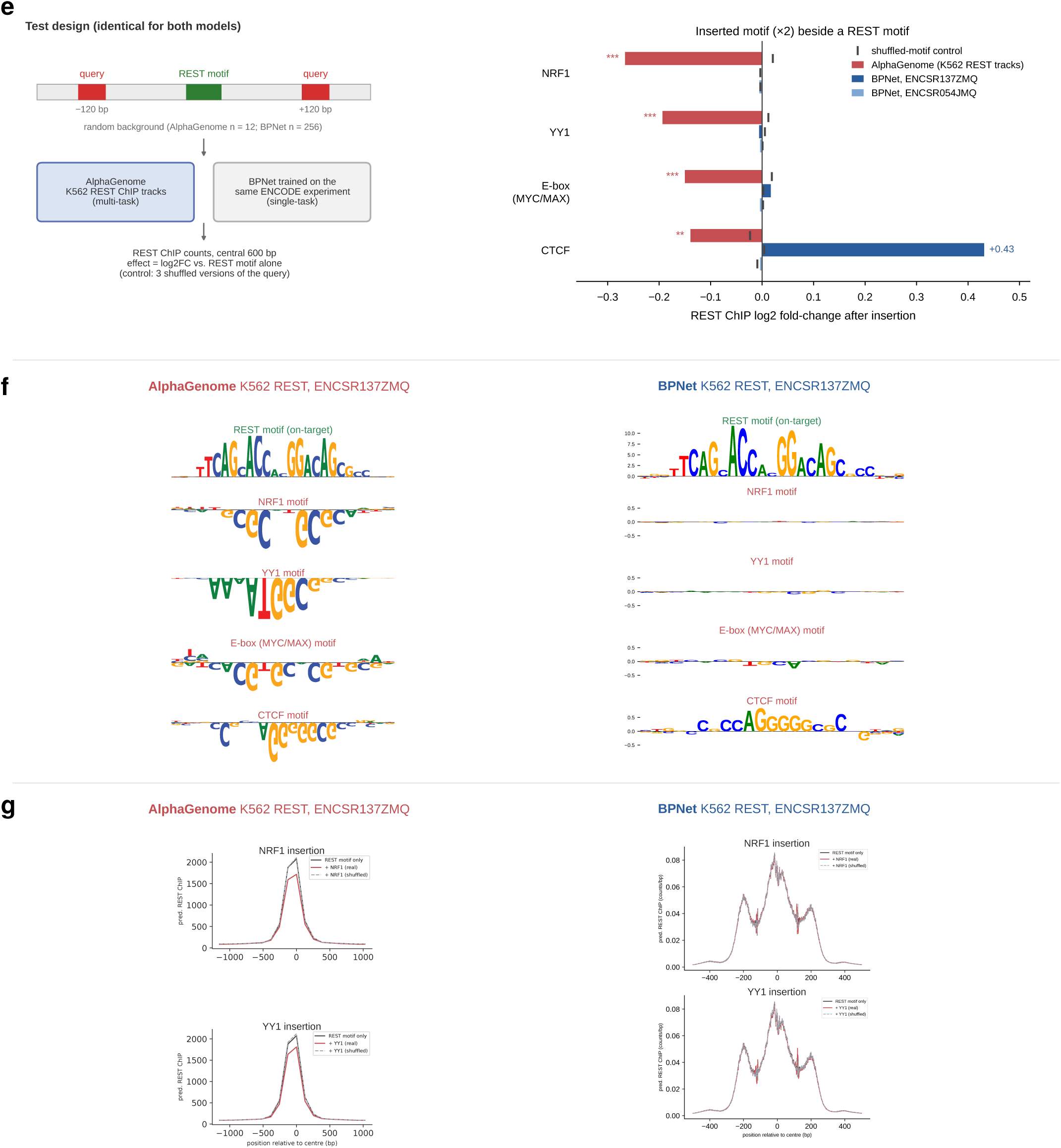
Enformer and Borzoi exhibit spurious OCT–SOX repression in fibroblasts, and off-target motifs repress AlphaGenome REST ChIP-seq predictions. **(a)** Predicted OCT–SOX insertion effects (4 copies at ±150 and ±200 bp) across the same 120 dermal-fibroblast enhancers as in Fig. 2b for Enformer and Borzoi (fibroblast DNase target ENCFF302JEV from ENCSR000EPO; multitask, red; medians −0.76 and −0.53, respectively, both ***P < 10⁻¹⁹, two-sided Wilcoxon signed-rank test) compared with matched single-task ChromBPNet (ENCSR000EPO; blue; median −0.08, n.s.). **(b–d)** Volcano plots of sequence-specific OCT–SOX insertion effects across all DNase and ATAC tracks in AlphaGenome (16,384-bp input; **b)**, Enformer **(c)** and Borzoi **(d)**, evaluated on the 30 highest-signal cardiac-fibroblast DNase peaks (ENCODE ENCSR000ENH) carrying 0–8 cumulative insertions (±150, ±200, ±250 and ±300 bp) of intact OCT–SOX versus a base-shuffled control motif. The x-axis shows the difference in per-insertion log₂ signal slope (intact minus shuffled) and the y-axis shows unadjusted −log₁₀ P (two-sided t-test on slope difference). Points are colored by significance at Benjamini–Hochberg FDR < 0.05 (green, repressive; orange, activating; gray, n.s.); stars mark stem/ESC/iPSC tracks and open circles mark fibroblast tracks, with track counts indicated in each legend. **(e)** Left, schematic of the K562 REST ChIP-seq cross-motif test: two copies of a query motif (or three base-shuffled controls) are inserted at ±120 bp around a central REST motif in random DNA backgrounds (AlphaGenome, n = 12 backgrounds, 16,384-bp input; BPNet, n = 256 backgrounds, 5-fold mean), and effects are measured as median log₂FC in predicted REST ChIP counts over the central 600 bp relative to the REST motif alone. Right, median insertion effects for NRF1, YY1, MYC/MAX E-box and CTCF in AlphaGenome (averaged K562 REST tracks for ENCSR137ZMQ and ENCSR054JMQ; red; repressed by 9–17% relative to shuffled controls, two-sided paired Wilcoxon ***P = 5 × 10⁻⁴, **P = 5 × 10⁻³) versus matched single-task BPNet models trained on ENCSR137ZMQ and ENCSR054JMQ (blue; ≤3% change for NRF1, YY1 and E-box, +0.43 log₂FC for CTCF in ENCSR137ZMQ, while on-target REST increases BPNet signal 17–35-fold). Black vertical ticks mark shuffled-motif controls. **(f)** ISM nucleotide contribution logos for the central on-target REST motif (top) and flanking inserted motifs in AlphaGenome (left; averaged K562 REST tracks) versus single-task BPNet trained on ENCSR137ZMQ (right). **(g)** Mean predicted K562 REST ChIP-seq profiles for sequences containing the REST motif alone, plus intact NRF1 (top) or YY1 (bottom) motifs, or plus their base-shuffled controls, in AlphaGenome (left) and BPNet (right).

**Supplementary Figure 3.**
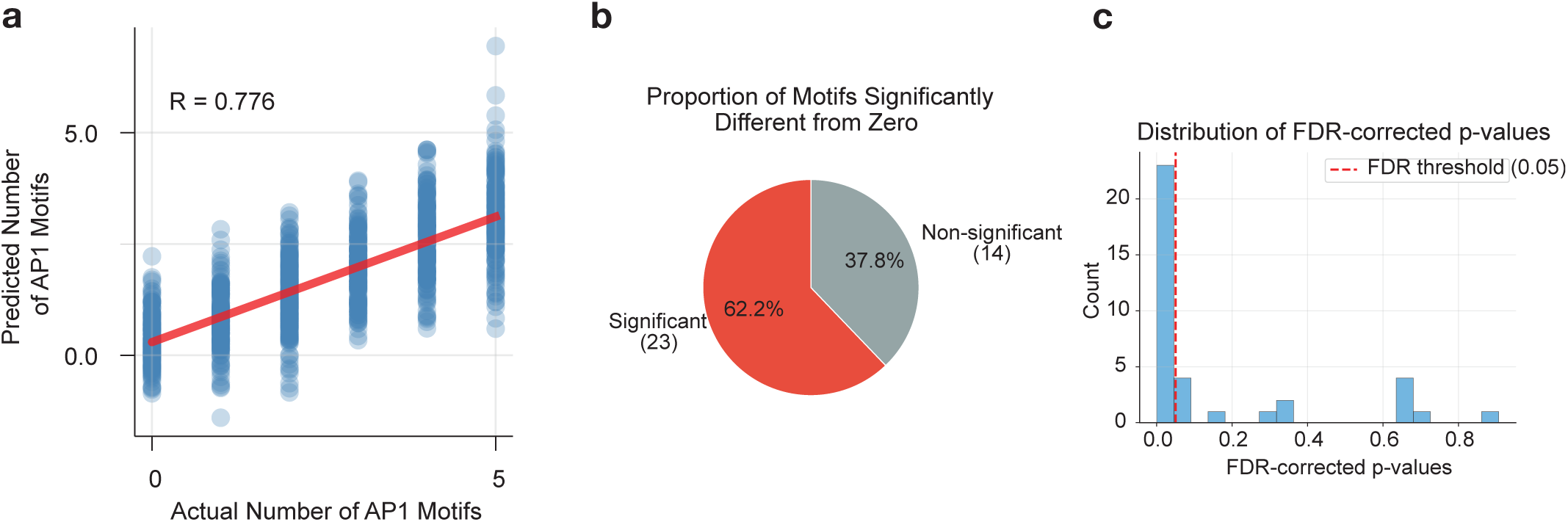
Performance and cross-motif sensitivity of the synthetic AP-1 counting head on DeepSEA/Beluga. **(a)** Predicted versus actual AP-1 motif copy number (0–5) on 1,000 synthetic 2,000-bp random DNA sequences for the linear counting head trained on frozen DeepSEA/Beluga penultimate features (Pearson r = 0.776; red line, linear fit). **(b)** Proportion of 37 sequence-dissimilar Vierstra TF motifs (fuzzy partial-match score < 50 relative to ATGAGTCAC) that significantly alter predicted AP-1 count when inserted at position 1,000 bp into 100 random backgrounds carrying two fixed AP-1 copies (23/37 [62.2%] significant at Benjamini–Hochberg FDR < 0.05, two-sided Wilcoxon signed-rank test). **(c)** Histogram of Benjamini–Hochberg FDR-adjusted P values across all 37 tested motifs (red dashed line marks FDR = 0.05).

**Supplementary Figure 4.**
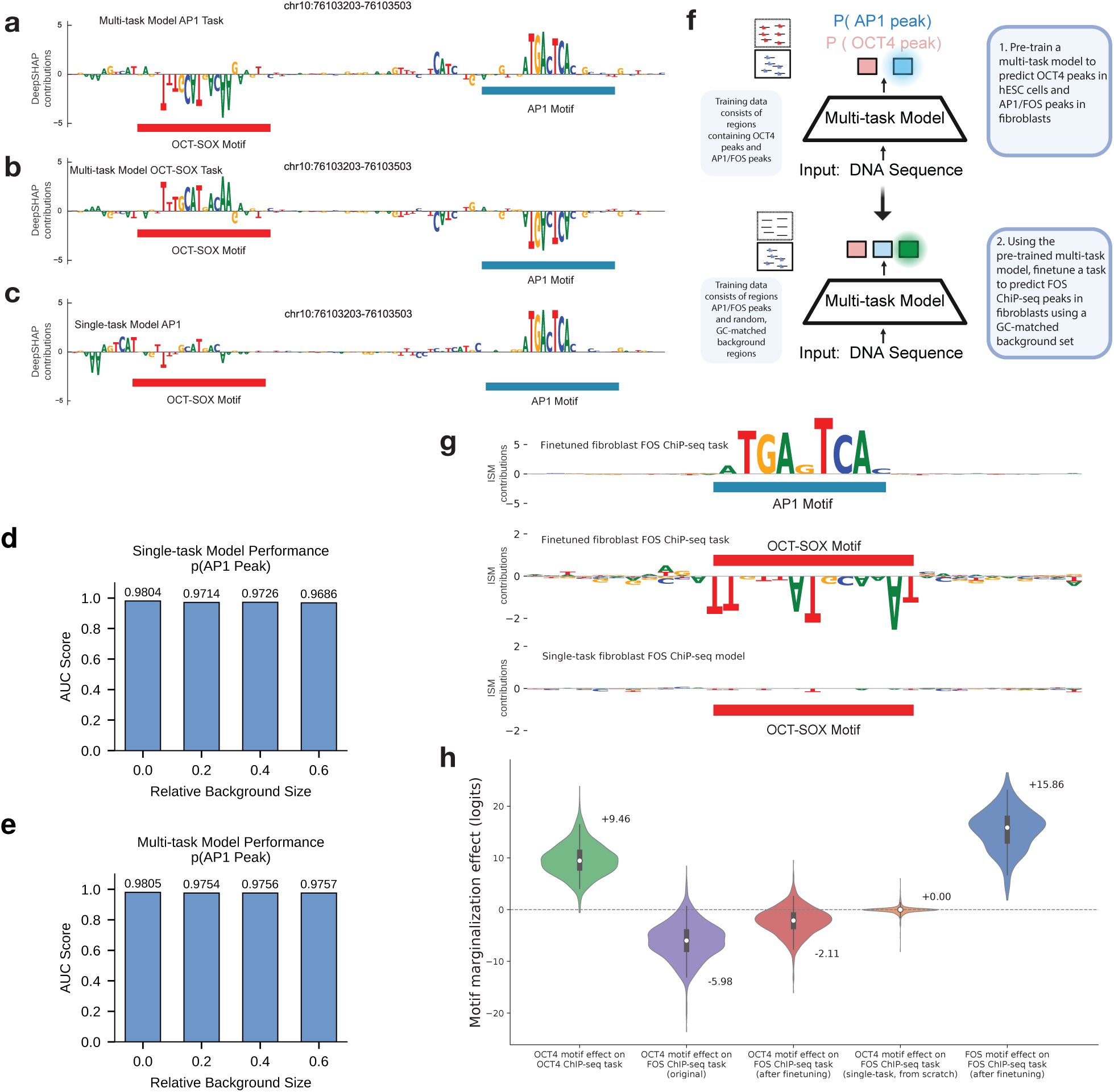
Controlled FOS/OCT4 locus-selection benchmarks and persistence of spurious OCT–SOX effects after standard fine-tuning. (a–c) DeepSHAP nucleotide contribution profiles across a 300-bp genomic window (chr10:76,103,203–76,103,503) containing endogenous OCT–SOX (red bar) and AP-1 (blue bar) motifs for the FOS task of the union-trained two-task model (**a**), the OCT4 task of the same two-task model (**b**) and the standard GC-matched single-task FOS model (**c**). **(d,e)** Held-out test-set ROC AUC for fibroblast FOS peak classification across training background proportions (0%, 20%, 40% and 60% GC-matched background regions) for the union-trained single-task model (**d**) and the two-task model (**e**). **(f)** Schematic of end-to-end task fine-tuning: starting from the pretrained two-task (FOS + OCT4) CNN, a new FOS output head was added and all model weights were fine-tuned on fibroblast FOS peaks versus an equal number of GC-matched genomic background regions. **(g)** Mean ISM contribution logos averaged across 24 motif-inserted 300-bp GC-matched background sequences for an inserted AP-1/FOS motif on the fine-tuned FOS head (top), an inserted OCT–SOX motif on the fine-tuned FOS head (middle) and an inserted OCT–SOX motif on a single-task FOS model trained from scratch (bottom). **(h)** Violin distributions of predicted logit shifts across 1,000 300-bp GC-matched background sequences after central motif insertion (medians labeled; dashed line marks zero): from left to right, OCT–SOX on the original OCT4 head (+9.46), OCT–SOX on the original two-task FOS head (−5.98), OCT–SOX on the fine-tuned FOS head (−2.11), OCT–SOX on a single-task FOS model trained from scratch (+0.00), and AP-1/FOS on the fine-tuned FOS head (+15.86).

**Supplementary Figure 5.**
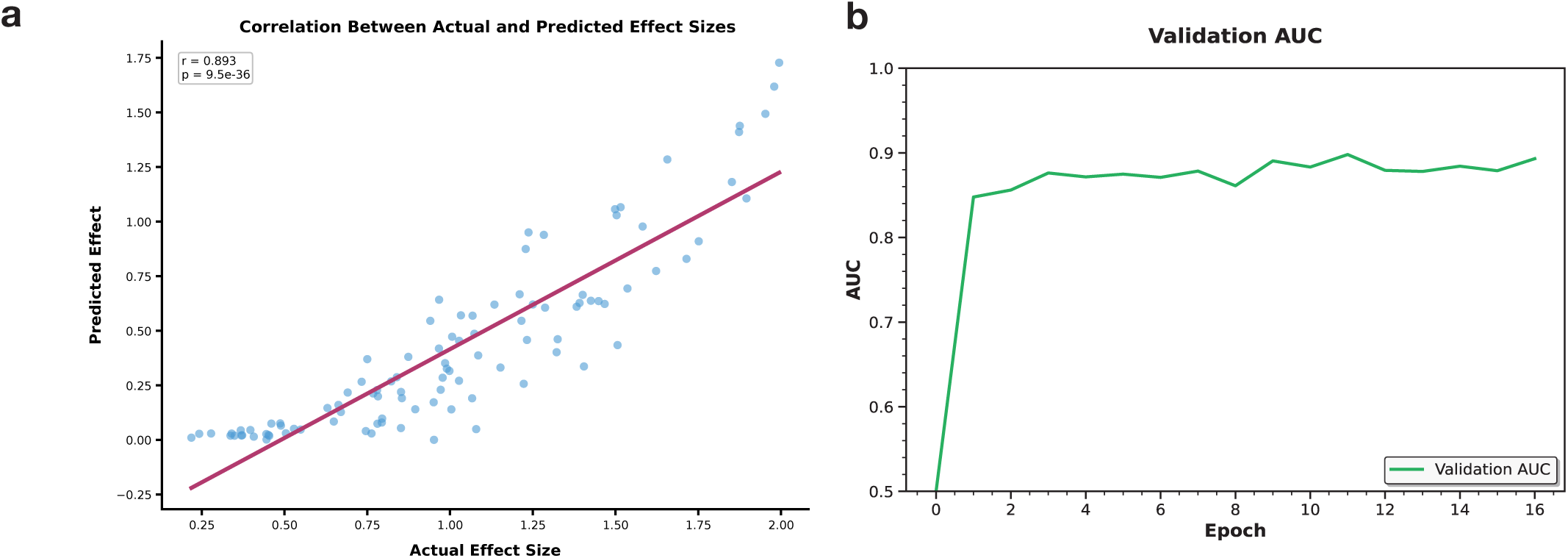
Active-task recovery in the synthetic multitask simulation and validation of the hidden-layer AP-1 probe. **(a)** Mean predicted insertion effect across active tasks (a□,□ = 1, averaged over 100 random 2,000-bp backgrounds) versus true assigned effect size e□ across the 100 synthetic motifs in the 50-task CNN simulation (Pearson r = 0.893, P = 9.5 × 10⁻³⁶; purple line, ordinary least-squares fit). **(b)** Validation-set ROC AUC across training epochs (n = 2,000 balanced synthetic 2,000-bp sequences with or without an AP-1 motif; early stopping with patience of 5 epochs) for the hidden-layer AP-1 probe evaluated in Fig. 5e.

**Supplementary Figure 6.**
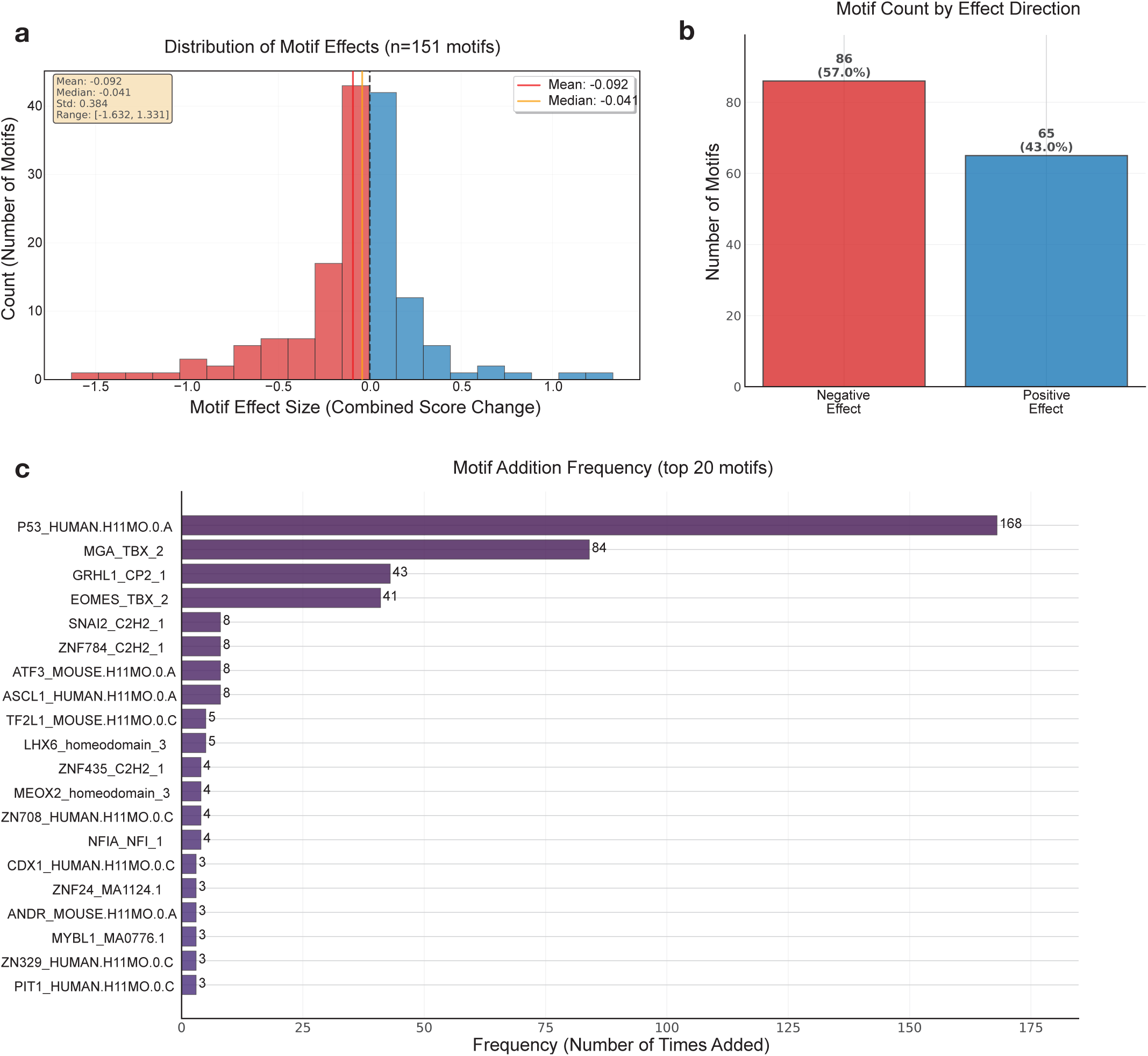
Motif effect distributions and insertion frequencies during greedy enhancer design. **(a)** Distribution of mean combined score changes (Δmelanocyte + Δkeratinocyte pre-sigmoid logits per insertion event) across all 151 Vierstra motif archetypes selected across the pooled greedy design runs (overall mean −0.092, median −0.041, s.d. 0.384; red, negative mean combined change; blue, positive mean combined change; Methods). **(b)** Counts of selected motif archetypes with a negative mean combined score change (86/151, 57.0%; off-target keratinocyte suppression exceeds on-target melanocyte activation) versus a positive mean combined score change (65/151, 43.0%). **(c)** Total number of insertion events across the pooled design runs for the 20 most frequently selected motif archetypes.

